# Maximum-entropy libraries of biological sequences under additive constraints

**DOI:** 10.64898/2026.12.29.777360

**Authors:** Zhihan Liu, Justin B. Kinney

**Affiliations:** Simons Center for Quantitative Biology, Cold Spring Harbor Laboratory, 1 Bungtown Rd., Cold Spring Harbor, New York 11724, United States

## Abstract

Sequence-to-function (S2F) models are rapidly advancing efforts to design proteins and gene regulatory elements that have desired properties. A major open problem in sequence design is how to create libraries of sequences that satisfy constraints on S2F-predicted traits but that are otherwise maximally random. Here we show that this problem is highly tractable when the S2F models are additive. First, we show how to generate “mean-constrained” libraries, which have a user-specified mean trait value but are otherwise as diverse as possible, as quantified by Shannon entropy. This process is very fast—essentially as fast as generating random sequences—and can constrain multiple additive traits simultaneously. Next, we adapt this approach to yield two additional types of maximum-entropy libraries: “region-constrained” libraries, in which sequences are restricted to a specified region of trait space; and “region-spanning” libraries, in which trait values are distributed approximately uniformly throughout such regions. Finally, we show that region-spanning libraries are particularly useful for exploring local regions of the S2F landscapes predicted by genomic AI models, despite the strong global nonadditivity of these models. These methods have been incorporated into a Python package called FujiSampler. Taken together, our results largely solve the problem of biological sequence design for additive S2F models.

## Introduction

There is growing interest in using sequence-to-function (S2F) models to engineer biological sequences [1–6]. In the context of gene regulation, researchers have sought to design cis-regulatory sequences with specified levels of activity [7–10] or with activity restricted to targeted cell types [11–13]. In protein engineering, there have been efforts to design proteins that meet a variety of specifications [14–16], such as stable folding [17], high expression [18], tight ligand binding [19], and catalytic function [20, 21]. These and other applications have the potential to transform the development of therapeutic proteins [3, 22], the construction of synthetic gene regulatory circuits [23, 24], and the fundamental understanding of sequence-function relationships [25] more generally.

Using S2F models to engineer sequences that have desired traits presents an inverse problem with two distinct challenges. The first is locating the region of sequence space in which sequences have the desired trait values. This challenge can be formidable because the density of sequences in trait space often varies by tens or even hundreds of orders of magnitude, creating strong entropic forces that search methods have to overcome. Researchers commonly address this challenge by iteratively exploring the S2F landscape [14, 20, 26–29]. Such iterative exploration of sequence space can be slow, however, owing to repeated queries of the S2F model, and generally comes with no guarantees of convergence.

The second challenge is sampling sequences from the identified region so that they are as different from one another as possible while still satisfying design constraints. Having such sequence diversity is important in experimental applications, as it can help ensure that at least some computationally designed sequences survive downstream experimental screening. Experiments on diverse designed sequences can also be used to critically evaluate S2F models or to provide data for improving such models. A variety of strategies have been described for promoting diversity in sequence libraries computationally designed using S2F models [27, 30–32]. But even after identifying the appropriate region of sequence space, these methods do not provide sequences independently sampled from a distribution that maximizes a measure of randomness (such as Shannon entropy), given specific design constraints, without the need for additional approximations.

Sequence-function relationships are, in general, highly complex and exhibit strong epistasis (interactions between positions) when viewed globally. In localized regions of sequence space, however, these landscapes are often well approximated either by additive models (in which each position contributes independently to the trait) [33–37] or by global epistasis models (in which sequence activity is a nonlinear function of a small number of additive traits [38–42]). Indeed, additive models (which are sometimes called Mount Fuji models in evolutionary contexts [43, 44]) have long been a workhorse of computational biology, both in the study of gene regulation and in the study of proteins [45–50]. This raises the question of whether the sequence design problem can be more readily solved when the traits that one wishes to constrain are additive.

Here we show that, for additive S2F models, both of the above-described challenges can be readily overcome. The region of sequence space corresponding to a targeted trait value can be rapidly identified using a convex optimization procedure that deterministically converges to the correct answer and involves no iterative exploration of sequence space. This yields the parameters of the unique maximum-entropy distribution on sequence space for which the average trait value predicted by the S2F model matches the target value [51, 52]. Because this distribution factorizes across positions, sequences can be sampled rapidly with perfect independence. The result is a “mean-constrained” maximum-entropy sequence library. A straightforward generalization of this procedure produces mean-constrained libraries for which multiple additive traits are simultaneously constrained. Next, we show that applying filtering and mixing operations to mean-constrained libraries can yield other types of maximum-entropy libraries: “region-constrained” libraries, in which sequences are restricted to a user-specified region of trait space, and “region-spanning” libraries, in which sequences have trait values that are spread approximately uniformly throughout such a region. The distinction between these two types of libraries arises because uniformly sampling sequences within a specified region of trait space can yield a highly nonuniform distribution of trait values.

These three library construction methods have been implemented in an open-source Python package called FujiSampler. We demonstrate FujiSampler’s capabilities in three biological contexts (Fig. 1): an additive model for transcriptional activity at the *lac* promoter of *Escherichia coli* [38, 50], a global epistasis model for protein GB1 involving two additive traits [55, 56], and a genomic AI model for enhancer activity in *Drosophila* cells [58].

**Fig. 1.**
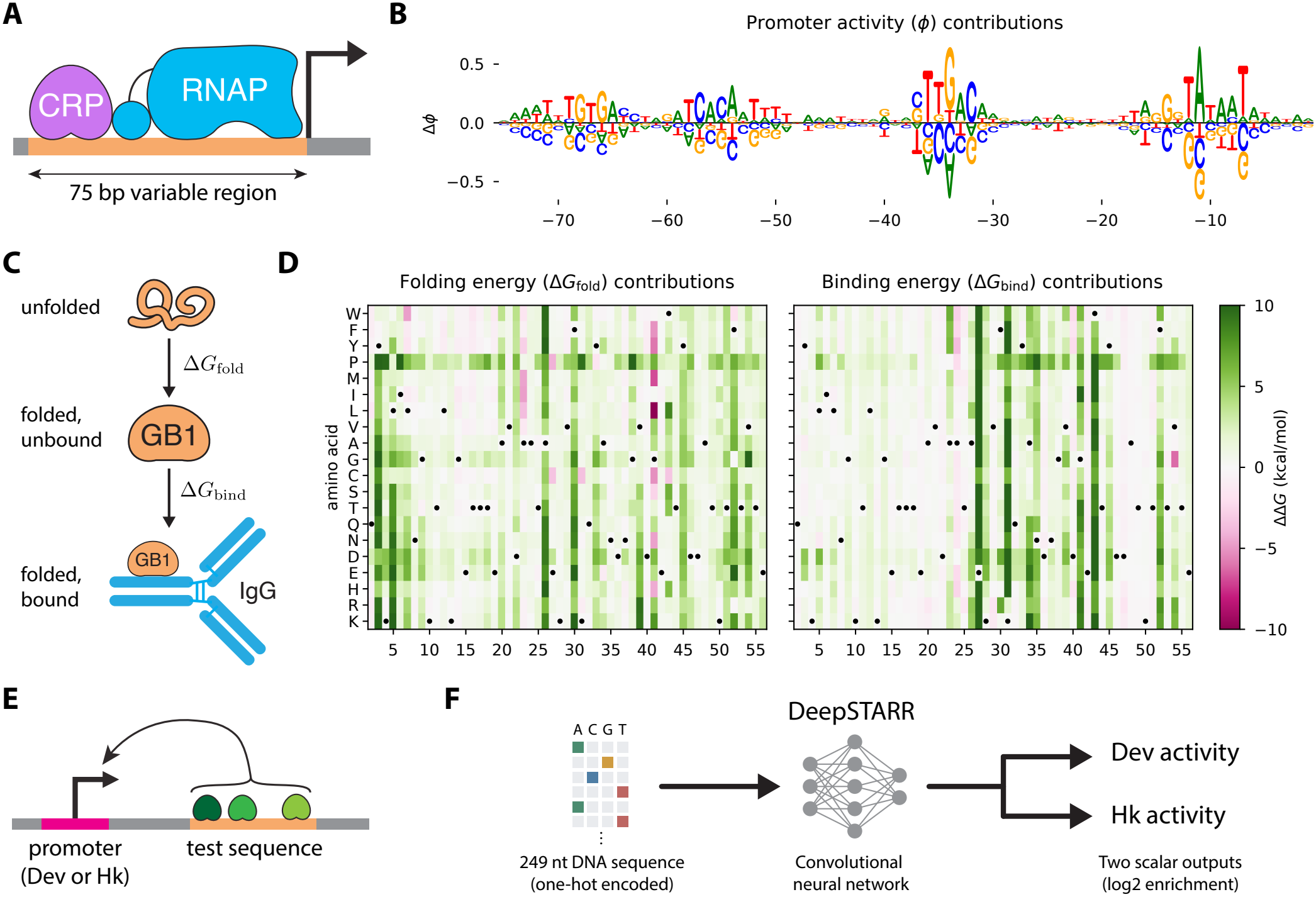
Three example S2F models. **(A)** A 75 bp region of the *lac* promoter, which contains binding sites for CRP and RNAP. **(B)** The parameters of an additive S2F model for promoter activity (L = 75, C = 4), shown as a sequence logo [53]. Positions are relative to the transcription start site. Parameters are shown in the zero-sum gauge [54], in which the four nucleotide contributions at each position sum to zero. Parameters were trained on the MPRA data of Kinney et al. [38] using MAVE-NN [50]. **(C)** The three-state biophysical model for GB1 proposed by Otwinowski [55]. **(D)** Additive S2F models for binding energy (right) and folding energy (left) inferred by Otwinowski [55] using the DMS data of Olson et al. [56]. The models cover positions 2–56 (L = 55, C = 20). Parameters are shown in the wild-type gauge [54], in which the wild-type residue at each position (marked by a dot) has zero contribution. The color scale saturates at ±10 kcal/mol. The wild-type binding and folding energies are 1.34 and −7.31 kcal/mol, respectively. **(E)** STARR-seq assays the enhancer activity of test sequences by placing them downstream of a fixed promoter and quantifying each one’s ability to transcribe itself [57]. **(F)** DeepSTARR is a convolutional neural network S2F model that, given a 249 bp DNA sequence, predicts enhancer activity for both a developmental (Dev) and a housekeeping (Hk) promoter [58]. Here we analyze only Dev activity.

## Results

### Three example landscapes

The first S2F model we consider is an additive model for transcriptional activity in bacteria. The *lac* promoter of *Escherichia coli* has long served as a model system for understanding gene regulation. Kinney et al. [38] investigated the effects of mutations to a 75 bp region of this promoter, a region that binds two regulatory proteins: the σ^70^ RNA polymerase holoenzyme (RNAP) and the cAMP-responsive transcription factor CRP (Fig. 1A). They first created a library of variant *lac* promoters mutagenized at ~ 12% per position, then used a massively parallel reporter assay (MPRA) to measure the activities of ~ 5 × 10^4^ of these variants. Here we study an additive model of promoter activity (Fig. 1B) that Tareen et al. [50] inferred from these data using the S2F modeling package MAVE-NN. For each variant sequence *s*, this model predicts a scalar latent phenotype *ϕ*(*s*). Model parameters have been shifted and scaled so that *ϕ* has mean zero and variance one when evaluated on random sequences, and can therefore be interpreted as a Z-score. We note that, because of the simplicity of this additive model and the nature of its training data, we expect model predictions to be accurate only for sequences that have a small Hamming distance relative to the wild-type *lac* promoter. At present, however, it is useful to consider model predictions over all possible sequences; a way to control for Hamming distance will be presented later.

The second S2F model is a global epistasis model for protein GB1. The B1 domain of protein G binds tightly to the constant region of IgG antibodies and has long served as a model system for studying proteins [59]. Olson et al. [56] performed a deep mutational scanning (DMS) experiment that measured the binding activity of variant proteins exhibiting nearly all possible pairwise mutations within this 56 aa domain. To quantitatively model these data, Otwinowski [55] proposed a biophysical model in which a variant protein molecule can have three possible states: unfolded and unbound, folded and unbound, and folded and bound to its target (Fig. 1C). This model further assumes that both binding energy (Δ*G*_bind_) and folding energy (Δ*G*_fold_) are additive functions of sequence (Fig. 1D), and that the fraction of bound protein (*p*_bound_) has the nonlinear form predicted by Boltzmann’s law. This landscape thus provides an example in which the latent phenotype is a two-dimensional vector, 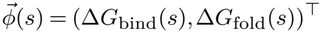, and in which different binding probabilities correspond to different regions of a two-dimensional trait space. Again, we consider the predictions of this model over the entirety of sequence space, despite our expectations that the predictions for 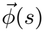 will be inaccurate far from the wild-type sequence.

The third model we consider is a deep neural network trained on data from a functional genomics assay called STARR-seq, which measures the ability of DNA sequences to act as eukaryotic enhancers (Fig. 1E). Using STARR-seq data collected for a genomic DNA library in *Drosophila* S2 cells, de Almeida et al. [58] trained a convolutional neural network called DeepSTARR (Fig. 1F). This model predicts two distinct enhancer activities, corresponding to a sequence’s ability to drive expression from a developmentally active promoter (Dev) and a housekeeping gene promoter (Hk). DeepSTARR is highly nonadditive, of course, but we will see that FujiSampler can be productively applied to this model due to the model being approximately additive within localized regions of sequence space.

### Random libraries do not efficiently cover trait space

Consider sequences of length *L* constructed from an alphabet of *C* characters. A common way to represent such sequences is using a *C ×L* one-hot encoded matrix, in which each element is a binary number indicating whether a specific character occurs at a specific position. Equivalently, we can think of this encoding as a vector 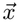. The predictions of an additive model for a single scalar trait can then be written in the form

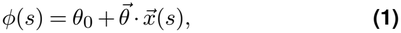

where *θ*_0_ is the baseline trait value and 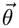 is a vector of *CL* model parameters.

Suppose one wishes to generate sequences that have trait values near some target value *ϕ*\*. The first thing one might try is generating random sequences, then keeping only those that have trait values close to the target. This process, however, is often too inefficient to be practical. Fig. 2A illustrates this for the *lac* promoter example: among 10^5^ randomly generated sequences, none has activity as large as that of the wild-type sequence (*ϕ* = 5.05), which lies ~ 5 standard deviations above the mean. Indeed, the full range of possible trait values extends over ~ 16 standard deviations, which is far wider than randomly sampling the (approximately Gaussian) distribution of trait values can cover in realistic applications.

**Fig. 2.**
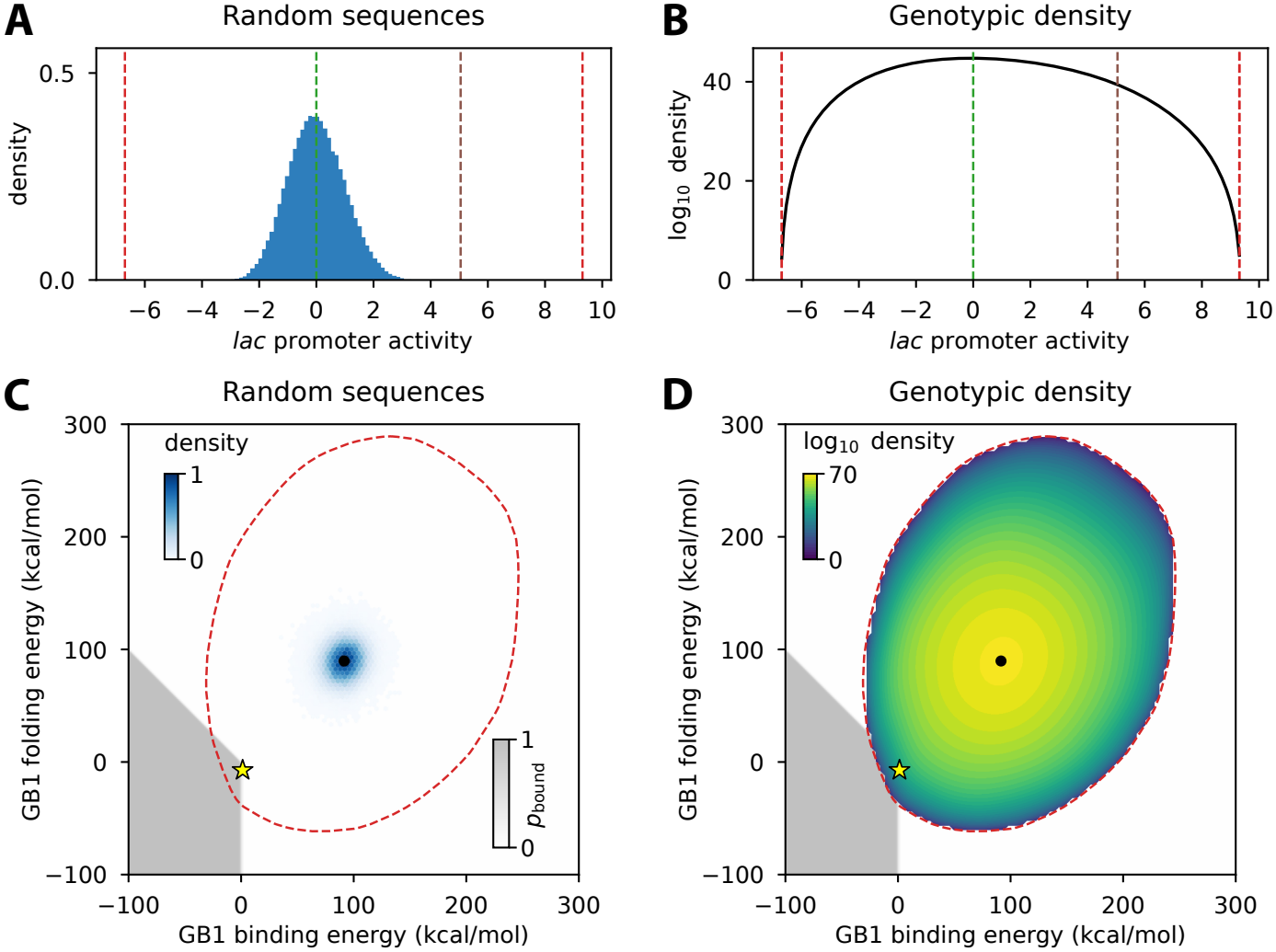
Random sequences and genotypic density. **(A)** Histogram of activity values for 10^5^ random *lac* promoter sequences, normalized to unit area. In A and B, dashed lines indicate the minimum and maximum possible activities (red), the mean activity of uniformly random sequences (green), and the activity of the wild-type sequence (brown). **(B)** Genotypic density over the accessible region of *lac* promoter trait values, estimated using the saddle-point approximation of Kinney [44]. The vertical axis shows the log number of sequences per unit activity. **(C)** Two-dimensional histogram of binding and folding energies for 10^5^ random GB1 sequences. The blue color scale indicates the number of sequences in each hexagonal bin divided by the largest bin count. In C and D, the red dashed line marks the boundary of the accessible region of trait space, the black dot indicates the mean trait vector, and the yellow star indicates the wild-type trait vector. Grayscale indicates the probability of IgG binding as a function of the binding and folding energies. **(D)** Genotypic density over the accessible region for protein GB1, again estimated using the method of Kinney [44]. The color scale shows the log number of sequences per unit area in trait space.

The reason for this is the dramatic variation that occurs in a quantity called genotypic density. Because the vectors 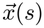 are high-dimensional, the projection of these vectors onto trait space via Eq. 1 causes some trait values to be populated by far more sequences than other trait values. Kinney [44] recently described a saddle-point approximation that allows genotypic density to be estimated with remarkable accuracy. Fig. 2B shows the result of this computation for the *lac* promoter model: genotypic density varies by over 40 orders of magnitude across the *ϕ* values accessible by sequences. This strong variation in genotypic density generates an entropic force that any method for sampling sequences at sparsely populated trait values must overcome.

A similar situation is found for protein GB1. Here the trait 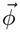 is a two-dimensional vector, the elements of which represent binding energy and folding energy (expressed in units of kcal/mol). The accessible region of trait space has an approximately oval shape and spans hundreds of kcal/mol along each axis (Fig. 2C). Random sequences are clustered tightly near the middle of this oval, at binding and folding energies both about +100 kcal/mol. By contrast, sequences that are predicted to be functional must have binding and folding energies ≲ 0 kcal/mol; these, along with the wild-type GB1 sequence, are clustered tightly in the lower-left corner of the accessible region. None of the 10^5^ random sequences generated for this figure falls anywhere close to this corner. This is because the genotypic density varies over ~ 70 orders of magnitude within the accessible region, and is very small in the region where functional protein sequences lie (Fig. 2D). Both examples underscore the need for computational methods that can readily generate sequences in specified regions of trait space, even when those regions are very sparsely populated.

### Mean-constrained libraries

We now show how to generate maximum-entropy libraries of sequences that have specified mean trait values. Going back to the *lac* promoter example, consider a probability distribution of the form

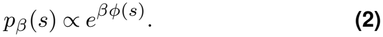

In statistics, these are called exponentially tilted distributions, with *β* being the distribution’s tilt. Tilted distributions have multiple useful properties. Because *ϕ*(*s*) is additive, sequences can be sampled from the distribution by independently choosing the character that occurs at each position. A library can therefore be sampled from *p*_*β*_(*s*) essentially as fast as random sequences can be constructed. Moreover, *p*_*β*_(*s*) can be centered over any target trait value *ϕ*\* within the interior of the accessible region by choosing an appropriate tilt *β*\*. Indeed, the resulting distribution *p*_*β*\*_(*s*) is the unique maximum-entropy distribution having mean trait *ϕ*\* (see SI Sec. S6 for proof).

All that remains is finding the tilt *β*\* corresponding to the target *ϕ*\*. Fortunately, this problem can be solved rapidly and deterministically using a one-dimensional convex optimization procedure. Thus, no iterative exploration of sequence space is required. Fig. 3A illustrates this capability for the *lac* promoter example.

**Fig. 3.**
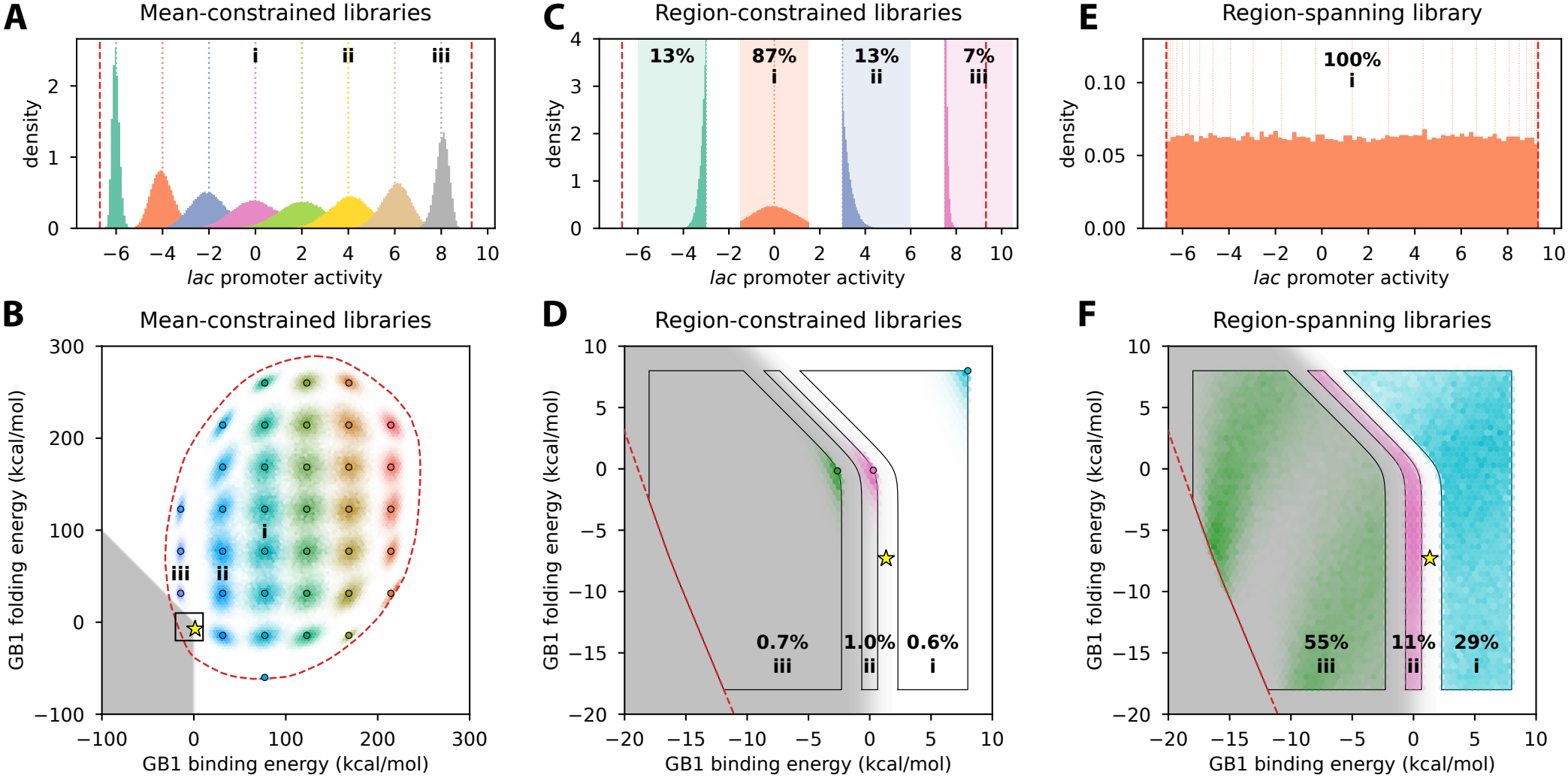
Mean-constrained, region-constrained, and region-spanning libraries. **(A)** Eight mean-constrained libraries for the *lac* promoter model. Each library contains 10^5^ sampled sequences. Dotted lines indicate the eight *ϕ*\* targets used as the mean trait values. Red dashed lines indicate the boundaries of the accessible regions of trait space. Roman numerals identify the libraries used for benchmarking in Fig. 4. **(B)** Thirty-six mean-constrained libraries for the GB1 model. Dots indicate target vectors 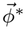. The box indicates the region shown in D and F. In B, D, and F, the yellow star indicates the wild-type trait vector and grayscale indicates the probability of IgG binding. Color intensity indicates sequence counts in hexagonal bins, on a linear scale specific to each library. **(C)** Four region-constrained *lac* promoter libraries corresponding to the shaded activity intervals [−6, −3], [−1.5, 1.5], [3, 6], and [7.5, 10.5]. Dotted lines indicate the mean activities *ϕ*\* of the corresponding proposal distributions. Percentages in C–F indicate sampling efficiencies. **(D)** Three region-constrained GB1 libraries, corresponding to low binding activity (p_bound_ < 0.02, cyan), medium binding activity (0.25 < p_bound_ < 0.75, pink), and high binding activity (p_bound_ > 0.98, green). In all three regions, both binding and folding energies are restricted to the interval [−18, 8] kcal/mol. Dots indicate the mean trait vectors 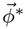 of the proposal distributions. Black outlines in D and F indicate the specified regions of trait space. **(E)** A region-spanning library of *lac* promoter sequences covering the entire range of accessible traits. Dotted lines indicate *ϕ*\* targets placed using the adaptive grid algorithm with z = 1.5 (SI Sec. S9). Target probabilities were computed by deconvolution, as in SI Fig. S1D. **(F)** Region-spanning libraries for the low-, medium-, and high-binding regions of GB1 trait space. The 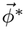 targets used here were placed using anisotropic Bridson sampling (see SI Sec. S10).

Each of the histograms reflects a maximum-entropy library of sequences designed to center on one of eight *ϕ*\* targets spanning the full range of accessible trait values.

This library construction procedure is readily extended to multiple additive traits. In this case, 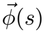 is a *K*-dimensional vector, and the tilted distribution has the form

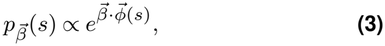

where 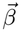 is the tilt vector. It is readily seen that 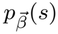 again factorizes across positions. Given a target trait vector 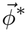 in the interior of the accessible region, the corresponding tilt 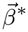 can again be found through convex optimization, and the resulting distribution 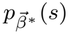 is again the unique maximum-entropy distribution having mean trait 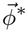. Fig. 3B shows 36 maximum-entropy libraries for protein GB1, each chosen to center on a different target 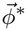. It is therefore quite easy to generate mean-constrained maximum-entropy libraries in which multiple additive traits are constrained simultaneously.

### Region-constrained libraries

Now suppose we wish to generate sequences that lie within a specified region of trait space but are otherwise unconstrained. Such “region-constrained” libraries can, it turns out, be constructed by applying simple filtering procedures to a mean-constrained library. First, we choose a target 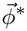 that lies in or near the region of interest ℛ. We then sample sequences from the mean-constrained library centered on 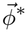, and filter these as follows: sequences that fall outside of ℛ are rejected, while those that fall within ℛ are accepted with probability 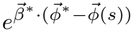. This second filtering step effectively undoes the exponential tilt factor of 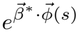 used to generate the mean-constrained library. This procedure requires that 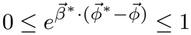 for all 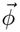 in ℛ, but this can be guaranteed by choosing 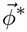 appropriately (see Methods and SI Sec. S8). The result is a set of sequences that are constrained to ℛ but that are otherwise maximally random.

Fig. 3C illustrates four example region-constrained libraries generated for the *lac* promoter model. Each region ℛ corresponds to an interval in trait space. The histogram within each region shows the distribution of trait values for the corresponding library, and the percentage indicates the sampling efficiency, i.e., the fraction of sampled sequences retained after filtering. We emphasize again that, although sequences are sampled uniformly in each region of sequence space, the corresponding distribution of trait values is expected to be highly nonuniform within ℛ due to variations in genotypic density. For the interval that straddles the origin, *β*\* = 0. The corresponding tilted distribution therefore yields purely random sequences, and sequences that fall within the interval require no additional filtering. For the other intervals, however, *ϕ*\* falls on the boundary closest to the origin, and substantial internal filtering is required. The resulting distributions pile up against the boundary, due simply to there being a larger genotypic density near that boundary than elsewhere in the interval.

To illustrate region-constrained sampling in the GB1 context, we defined three distinct regions corresponding to low, medium, or high values of *p*_bound_ (Fig. 3D). We further constrained these regions to a (relatively small) rectangular area containing the wild-type GB1 sequence. Within each region, the genotypic density is sharply peaked near the corresponding target 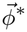. As a result, the sampled sequences cluster very tightly around these targets in trait space. The resulting sampling efficiencies are also substantially lower than those for the *lac* example. Nonetheless, the speed with which candidate sequences can be sampled from the corresponding mean-constrained library still makes the region-constrained sampling procedure practical.

### Region-spanning libraries

The highly skewed nature of trait distributions in region-constrained libraries raises the question of whether it is possible to generate libraries that are more uniformly distributed in trait space but are otherwise maximally random. This is readily accomplished by using mixtures of mean-constrained libraries, yielding what we call “region-spanning” libraries. First, multiple 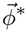 targets are placed throughout the region of interest, and their corresponding 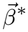 tilts are computed. A deconvolution step then weights these targets so that the estimated density of generated sequences is approximately the same at each target. To generate a sequence, a target is chosen with probability proportional to its weight. A sequence is then drawn from the corresponding mean-constrained library. The sequence is kept if it falls within the region ℛ and is discarded otherwise.

There are multiple possible ways to choose the targets used to fill a given region. In the case of a single trait, we have found that an adaptive target placement algorithm that accounts for the *ϕ*\*-dependent widths of mean-constrained distributions yields the most uniform libraries (see SI Fig. S1). Fig. 3E shows a region-spanning library for the *lac* promoter model generated using this choice of targets, with ℛ defined to be the entire accessible region of trait space. The resulting distribution of trait values is remarkably uniform. Moreover, because the probability of sampling a sequence depends only on its trait value, the generated sequences are maximally random given this marginal trait distribution (SI Sec. S11).

For two or more traits (Fig. 3F), the question of how to choose the targets becomes more complicated. SI Fig. S2 illustrates three different target placement methods: placement on a uniform grid, placement using the volume-filling algorithm of Bridson [60], and placement using a version of the Bridson algorithm that adjusts placement based on the covariances of nearby mean-constrained libraries. In this example, however, the three target placement algorithms produce nearly identical libraries, due to the three regions ℛ being small compared to the spread of each mean-constrained library.

In the GB1 example (Fig. 3F), region-spanning sampling yields reasonably uniform coverage of the low- and medium-binding regions. In the high-binding region, however, the distribution of sampled traits is highly nonuniform, with most sequences concentrated in two distinct diagonal stripes. This nonuniformity arises from the breakdown of a Gaussian approximation near the boundary of the accessible region. Nevertheless, the resulting region-spanning libraries still have maximum entropy given their marginal trait distributions.

### Implementation and benchmarking

We have implemented the three library construction methods described above (mean-constrained, region-constrained, and region-spanning sampling) in a Python package called FujiSampler. This package also provides functions for estimating genotypic density and for computing the boundary of the accessible region of trait space.

We are not aware of any other software that implements maximum-entropy library design for additive S2F models. To benchmark FujiSampler’s performance, we therefore compared it to two simple alternative greedy algorithms, each of which starts from a random sequence and iteratively mutates it to approach a target trait value drawn from the competing FujiSampler library. The two greedy algorithms differ in whether the best or a random position is mutated at each step. Additional details are provided in SI Sec. S12.

Fig. 4 shows the benchmarking results. We find that FujiSampler is faster (often by more than an order of magnitude) than both of the greedy algorithms in 15 of the 16 design tasks tested, while at the same time it generates libraries that are essentially as diverse or more diverse. The sole exception is the region-constrained library of low-binding GB1 sequences (Fig. 3D, i). But even here, FujiSampler takes only 17% longer than the best-position greedy algorithm; this is due to the exceptionally low sampling efficiency for this region (0.6%). We thus find that FujiSampler performs favorably relative to these alternative approaches.

**Fig. 4.**
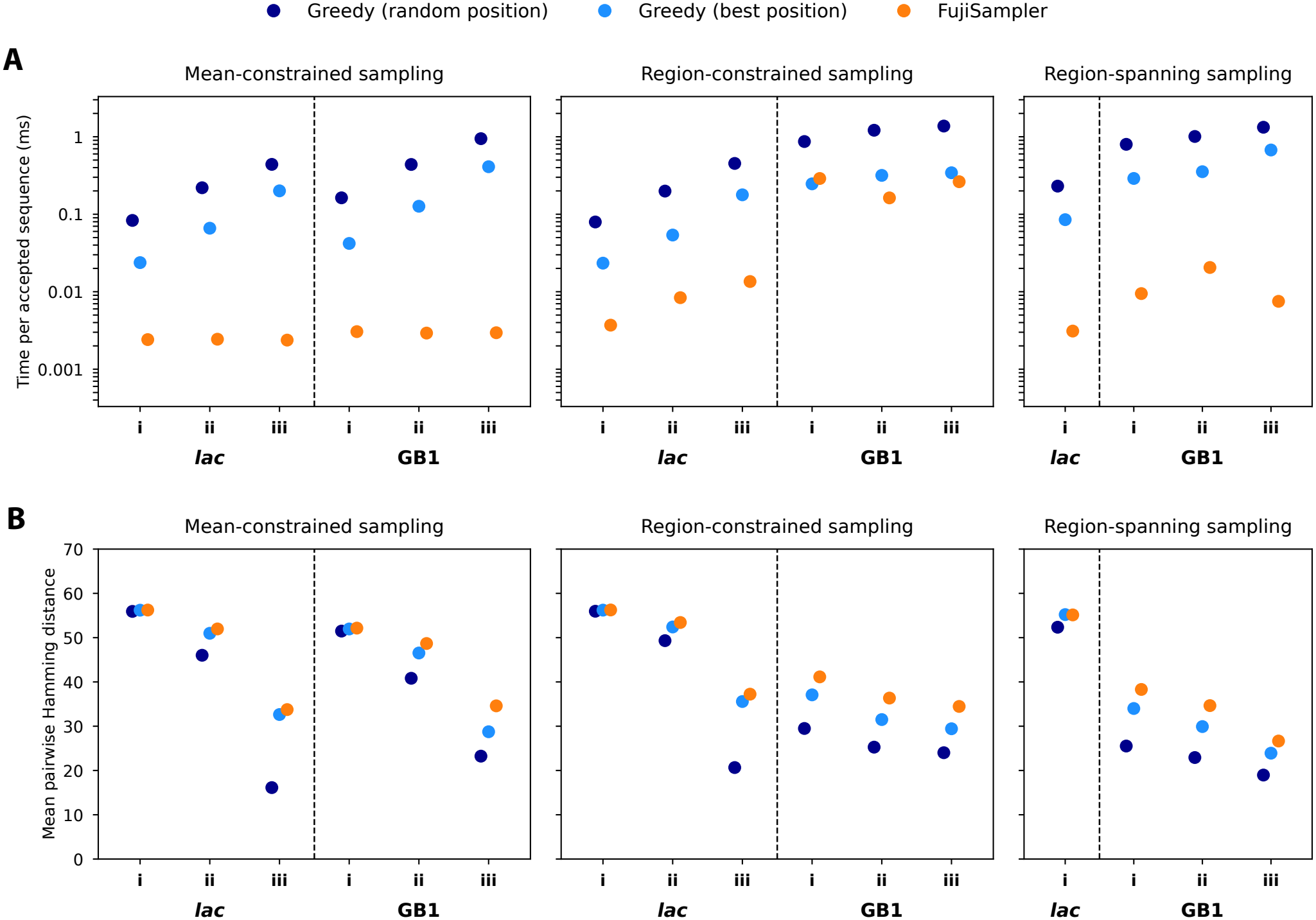
Benchmarking results. FujiSampler and two greedy algorithms were compared on 16 sampling tasks drawn from Fig. 3, as indicated by Roman numerals. **(A)** Sequence generation time per accepted sequence, excluding setup. **(B)** Mean pairwise Hamming distance between accepted sequences. Dots indicate means across five replicates. Standard errors were generally smaller than the size of the dot and are not shown. SI Tables S1 and S2 report corresponding numerical values.

### Application to genomic AI models

The biggest limitation of FujiSampler is its restriction to additive models. Indeed, the ability of deep neural networks (DNNs) to recapitulate the nonadditivity of real sequence-function relationships is one reason for their remarkable success in describing functional genomics data. Even so, biological traits are often well approximated by additive models (or nonlinear functions thereof) in localized regions of sequence space. We therefore reasoned that controlling for Hamming distance from a fixed wild-type sequence might allow FujiSampler to design sequences that have a wide range of DNN-predicted activities. If so, FujiSampler might be useful for designing biological sequences based on DNN models, despite its additivity requirement.

To test this hypothesis, we applied FujiSampler to DeepSTARR. First, we selected a wild-type sequence known to have substantial enhancer activity. We then constructed an additive approximation to DeepSTARR (Dev) by using *in silico* saturation mutagenesis. The resulting model (Fig. 5A, upper heatmap) agrees (by construction) with the DeepSTARR predictions for the wild-type sequence and for all of its single-nucleotide mutants. There are no guarantees, however, that this additive model will recapitulate DeepSTARR predictions beyond a Hamming distance of one.

**Fig. 5.**
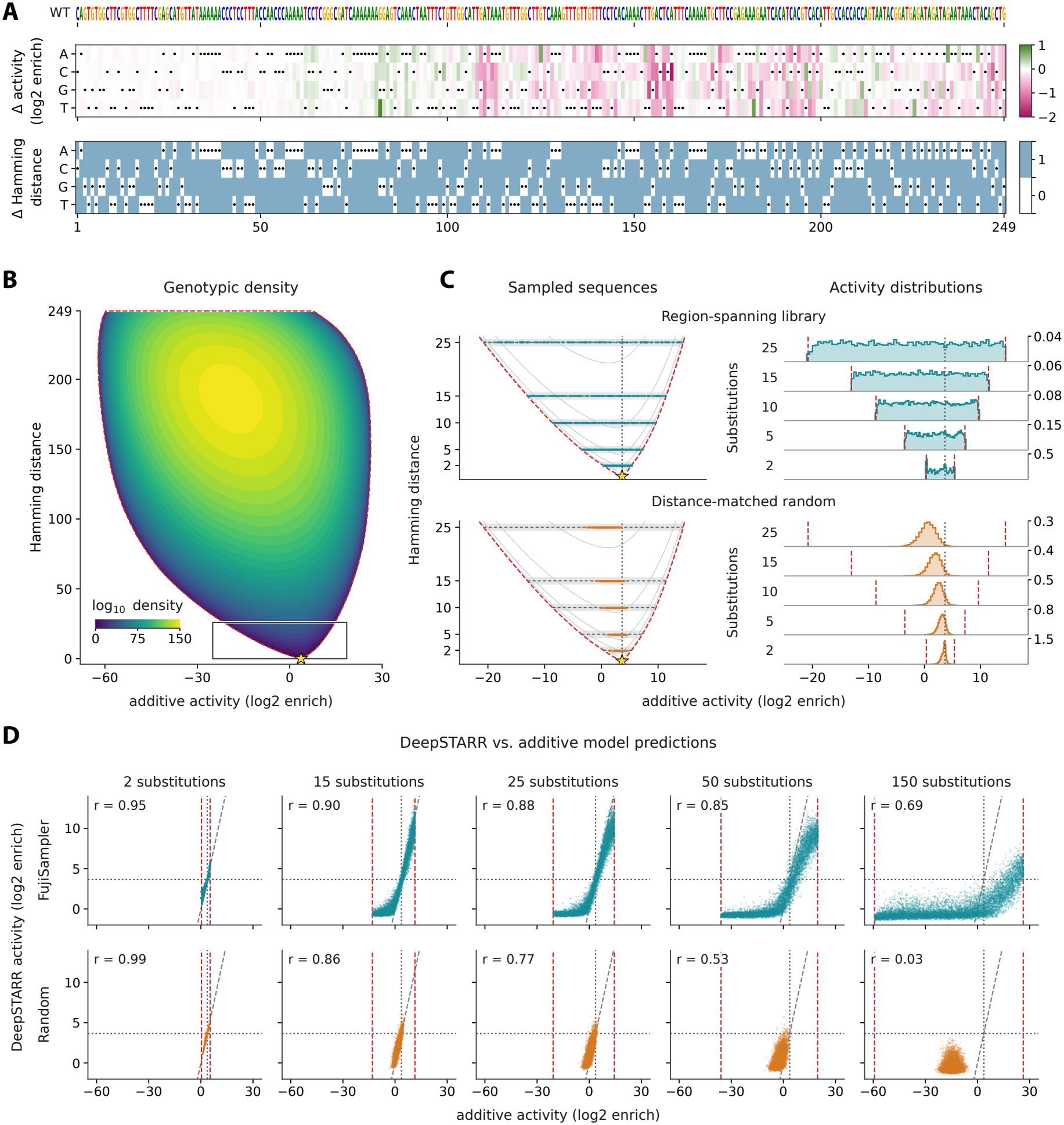
Application to a genomic AI model. **(A)** Top, a 249 bp DNA sequence from the *Drosophila* genome (dm3, chr2R:14,213,152–14,213,400) with substantial DeepSTARR (Dev) activity (log_2_ enrichment of 3.66). Middle and bottom, the parameters of two additive models, both shown in the wild-type gauge [54]. The first model approximates DeepSTARR activity and was obtained by *in silico* saturation mutagenesis. The second model gives the Hamming distance from the wild-type sequence. Black dots indicate wild-type bases. **(B)** Joint genotypic density for additive activity and Hamming distance. **(C)** Region-spanning libraries generated using FujiSampler (top) and libraries of random mutants (bottom) at Hamming distances of 2, 5, 10, 15, and 25. Left, 300 sequences from each library, shown in the boxed region of panel B. Gray curves indicate contours of genotypic density. Horizontal dashed lines span the accessible range of additive activities at each Hamming distance. Right, histograms of additive activity for all 10^4^ sequences in each library. **(D)** Comparison of DeepSTARR and additive model predictions for region-spanning libraries (top) and libraries of random mutants (bottom). Dashed lines indicate y = x. Values of r indicate Pearson correlations. Dotted lines in panels C and D indicate wild-type activity. Vertical red dashed lines in C (right) and D indicate the minimum and maximum accessible additive activities at each Hamming distance.

Next, we used FujiSampler to generate multiple region-spanning libraries, with each library having as wide a range of additive activities as possible while maintaining a fixed Hamming distance. This was possible because Hamming distance itself is an additive trait (Fig. 5A, lower heatmap). Fig. 5B shows the joint genotypic density for Hamming distance and additive activity. Fig. 5C shows the regions of this two-dimensional trait space used to generate five of these libraries, as well as the distribution of additive activity values for each. As expected, the resulting region-spanning libraries have a far wider range of additive activities than do randomly mutated sequences at the same Hamming distance.

We then asked how well the additive activities of sequences in these libraries matched the predictions of DeepSTARR. Across 1,000 different wild-type sequences, that additive model predictions for random mutants correlated unexpectedly well with DNN-predicted activities (Fig. S4A). Moreover, for the wild-type sequence in Fig. 5A, we found that the dependence of DeepSTARR activity on additive activity resembled a ReLU function over a wide range of Hamming distances (Fig. 5D). At Hamming distances of 15 and 25, DeepSTARR activity was approximately constant below a threshold additive activity and increased linearly above this threshold with slope approximately one. At higher Hamming distances the slope decreases and the scatter increases, but the general functional relationship remains.

Region-spanning libraries also consistently exhibited a wider range of DeepSTARR-predicted activities than libraries of random mutants at every Hamming distance tested (SI Fig. S4B). Similar results were obtained for the 1,000 other wild-type sequences (SI Fig. S4C). Most of this increase came from higher predicted activities (SI Fig. S4D). At a Hamming distance of 35, for example, the 99th percentile of predicted enrichment was a median ~ 27-fold higher for region-spanning libraries than for libraries of random mutants, while the 1st percentile barely changed. We thus find that FujiSampler is able to generate sequences with wide ranges of DNN-predicted activity, despite its reliance on an additive approximation of the DNN landscape.

## Discussion

Despite the widespread use of additive S2F models in biology, the problem of generating sequences subject to constraints on additive traits has received remarkably little attention. Here we have shown that this problem admits a surprisingly general and computationally efficient solution. Specifically, we have developed the theory and algorithms needed to construct three types of maximum-entropy libraries, demonstrated their utility in a variety of biological contexts, and implemented these methods in an open-source Python package called FujiSampler.

The tractability of this problem follows from a specific property of additive S2F models. Because each position contributes independently to each trait, the maximum-entropy distribution constrained by the mean values of these traits factorizes across sequence positions. This allows the parameters of the distribution to be determined by convex optimization (Eq. 11, Methods) without computationally exploring sequence space. It also allows us to generate independent sequences essentially as fast as we can generate random sequences. The rapidity of this process makes it practical to construct region-constrained and region-spanning libraries by filtering and mixing mean-constrained libraries.

The present work grew out of our previous studies of the genotypic density of additive S2F models [44]. The underlying mathematical methods, however, have a long history. The methods FujiSampler uses to compute tilt parameters are well known in the fields of statistics [61], statistical physics [62], and information theory [51]. The mathematical basis for constructing mean-constrained libraries of biological sequences can also be traced to at least Saven and Wolynes [63] in the context of proteins (see also Zou and Saven [64]), and to Sengupta et al. [65] in the context of transcription factor binding. Nevertheless, these ideas had yet to be developed into a general and practical solution to the problem of library design under additive S2F models. The region-constrained and region-spanning libraries that we describe are also, to our knowledge, novel.

A variety of methods have been developed for generating biological sequences using neural network S2F models [66, 67], including methods that explicitly aim to balance trait optimization against library diversity [30, 68]. Of particular relevance is the work of Zhu et al. [32], who formulated the problem of maximizing sequence entropy subject to a lower bound on mean predicted fitness. However, because their fitness model was a neural network, the resulting maximum-entropy distribution did not factorize across positions. To facilitate experimental library synthesis, they therefore approximated this distribution by one that does factorize. The authors also assessed the tradeoff between mean fitness and sequence diversity by empirically characterizing multiple tilt parameters, whereas we directly solve for the tilt parameter using convex optimization.

Although the mathematical framework described here applies to arbitrary numbers of additive traits, FujiSampler currently supports region-constrained and region-spanning sampling only for one or two traits. Moreover, the region-spanning libraries constructed by FujiSampler are sometimes highly nonuniform in the specified region of trait space. One example is the high-binding library in Fig. 3F, which exhibits two distinct stripes rather than uniform coverage. This reflects a breakdown near the boundary of the accessible region in the Gaussian approximation used to describe tilted distributions, an approximation that FujiSampler also uses to estimate genotypic density. Future work that elucidates and corrects for these deviations from Gaussianity could improve the ability to design sequences with extremal activities.

The additivity requirement is the biggest limitation of FujiSampler. Many empirical sequence-function relationships are known to exhibit epistatic interactions [56, 69, 70], and state-of-the-art genomic AI models are strongly nonlinear when viewed over large regions of sequence space. Nevertheless, many empirical sequence-function relationships are well described either by additive models or by global epistasis models [38, 40, 55, 71, 72], and multiple computational methods have been developed to learn these types of models from high-throughput mutagenesis data [50, 73, 74]. Our demonstration of FujiSampler in the context of an additive model for *lac* promoter activity and a global epistasis model for protein GB1 shows how it can be readily applied to both situations. Our DeepSTARR analysis further demonstrates that local additive approximations to genomic AI models can remain useful for sequence design over unexpectedly large Hamming distances.

Looking forward, we envision a variety of applications for FujiSampler. Efforts are currently underway to model the activities of many different proteins using global epistasis models that involve two or more additive latent traits [41, 75–77]. FujiSampler provides a particularly simple way to design sequences based on these models, either for experimental validation or for generating data that can be used to improve the models. By maximizing sequence entropy subject to specified design constraints, FujiSampler avoids introducing additional sequence preferences that might bias experimental tests of a model or limit the utility of the resulting training data. Similar arguments hold for genomic AI models of gene regulation: when S2F neural network models are used for designing regulatory elements (e.g., cell-type-specific promoters), the maximum-entropy guarantees provided by FujiSampler can be leveraged to generate sequences that exhibit specific quantitative activities while respecting constraints on Hamming distance.

More generally, remarkably few principles have been identified that govern the structure of sequence-function relationships described by genomic AI models. Our DeepSTARR analysis illustrates one way that FujiSampler can be used to investigate this structure. In particular, it will be interesting to see whether the approximately rectified linear relationship we observed in Fig. 5D holds for other genomic AI models and, if so, what it says about sequence-function relationships more generally.

## Methods

### Preliminaries

We consider sequences of length *L* constructed from an alphabet of size *C*. Sequences, characters, and positions are respectively represented by the variables *s, c*, and *l*. Each sequence *s* is assigned a *K*-dimensional trait vector 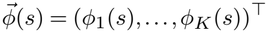, and each exponentially tilted distribution is defined by a tilt vector 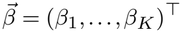. Arrows denote vectors and dots denote inner products. When *K* = 1 (such as with the *lac* promoter model), we represent these quantities as scalars: *ϕ* and *β*.

### *lac* promoter model

Tareen et al. [50] used MAVE-NN to fit an additive model of *lac* promoter activity (Fig. 1B) to the sort-seq MPRA data of Kinney et al. [38] (experiment “full-wt”). This model is distributed with MAVE-NN under the name `sortseq_mpa_additive`. For the present study, we set *θ*_0_ = 0, shifted the four parameters at each position to have mean zero, and rescaled all parameters by a common factor so that *ϕ* has variance one over uniformly random sequences.

### GB1 biophysical model

The binding and folding energies (Δ*G*_bind_ and Δ*G*_fold_) are modeled as additive functions of sequence. Together these energies determine the probability that a GB1 molecule is both folded and bound to IgG antibody via the equation,

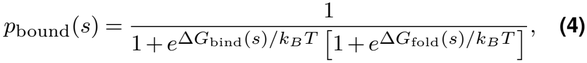

where *k*_*B*_ *T* = 0.59 kcal/mol is the thermal energy scale at room temperature. Interpreting *p*_bound_ as the activity assayed in the deep mutational scanning (DMS) experiment of Olson et al. [56], Otwinowski [55] inferred the parameters of both additive models; we adopt these parameters here (Fig. 1D).

### Tilted distributions

Exponentially tilted probability distributions on sequence space have the form

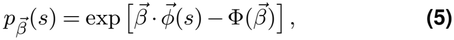

where the vector 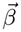 is the tilt of the distribution and

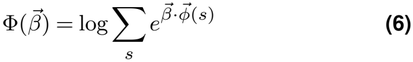

is the log partition function, which ensures that the distribution is normalized. The resulting marginal distribution of trait values is written 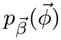. The function 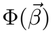 plays an important role in what follows, as its derivatives give the cumulants of 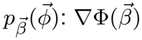 is the mean trait vector, 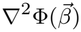 is the trait covariance matrix, and so on. Note that this is true regardless of the mathematical form of 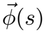.

### Trait additivity

From this point on we assume that 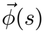 is an additive function of sequence, i.e., that the elements of 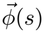 are given by

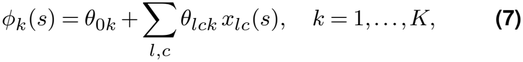

where *θ*_0*k*_ is the baseline value for the *k*th trait *ϕ*_*k*_, *θ*_*lck*_ quantifies the effect of character *c* at position *l* on *ϕ*_*k*_, and *x*_*lc*_(*s*) is a one-hot encoding of sequence (it equals 1 if *c* occurs at position *l* in sequence *s* and equals 0 otherwise). In what follows, we use 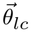 and 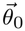 to denote the *K*-dimensional vectors with elements *θ*_*lck*_ and *θ*_0*k*_, respectively.

Additivity makes it easy to sample sequences from tilted distributions, as the probability 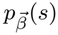 becomes the product of the position-specific probabilities of each character in *s* (see SI Sec. S2). Moreover, these position-specific character probabilities have a simple mathematical form:

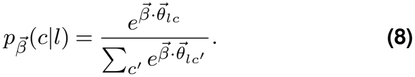

To generate sequences distributed according to 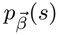, we sample the characters of *s* independently at each position using Eq. 8, then concatenate these into a sequence.

Additivity also allows Φ to be expressed in closed form:

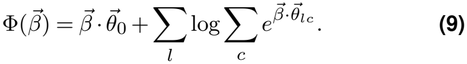

Expressions for 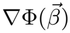 and 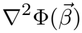 follow (see SI Sec. S3). We can therefore compute the exact mean and covariance matrix of 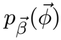 without summing over all possible sequences, as Eq. 6 might suggest we need to do.

### Trait independence

In addition to additivity, we require that the *K* components of 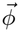 be affinely independent, i.e., there is no nonzero vector 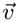 such that 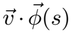 is constant for all sequences *s*. This is a reasonable requirement, since if any of the traits were expressible as an affine combination of the other traits, one would not be able to independently specify its value when designing sequences. Mathematically, affine independence ensures that the covariance matrix of 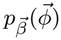 is nonsingular at all 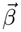, and that Φ is a strictly convex function of 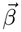 (see SI Sec. S4).

### Tilt alignment

Given a target trait vector 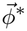, we aim to generate a maximally random library with mean trait vector 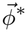. We do this by sampling sequences according to 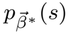, where the tilt 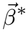 is chosen so that 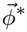 is the mean of the trait distribution 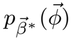. We refer to the problem of identifying 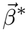 given 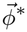 as aligning the tilt to the target. Solving this alignment problem requires solving the nonlinear equation

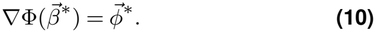

Because Φ is convex, this problem can equivalently be formulated as

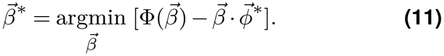

Interestingly, the minimum value of this objective function is the Shannon entropy of the resulting tilted distribution (SI Sec. S6). SI Fig. S3 illustrates this alignment process for the *lac* promoter model. Although Eq. 11 has no closed-form solution in general, it can be solved efficiently using damped Newton’s method with a backtracking line search [78], which guarantees convergence whenever a finite solution exists (SI Secs. S4 and S5).

### Accessible region

We define the accessible region *A* as the convex hull of the trait vectors 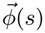 over all sequences *s*. Equivalently, *A* is the set of all possible mean trait vectors that can be obtained by varying the probability distribution on sequence space. Assuming the elements of 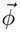 are affinely independent, every target 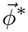 in the interior of *A* has a unique aligned tilt 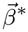 (see SI Sec. S5 for proof). Targets on the boundary of *A*, however, require that some sequences be assigned zero probability, which is impossible for any finite tilt. Fig. 2 shows the 1D accessible region of *ϕ* in the *lac* promoter example (A,B) and the 2D accessible region of 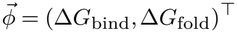 in the GB1 example (C,D). Fig. 5B shows the 2D accessible region of additive activity and Hamming distance in the DeepSTARR example.

### Boundary of the accessible region

A point on the boundary of *A*, commonly denoted bd *A*, can be found by choosing a unit vector 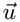 and selecting the sequence 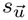 that maximizes 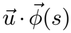. By additivity, the character at each position l in 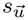 can be found by maximizing 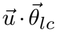. The resulting support function,

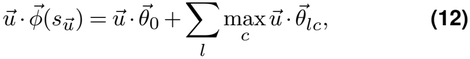

provides the location of bd *A* in the direction 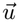 relative to the origin. FujiSampler uses Eq. 12 to compute bd *A*. For K = 1, the two directions +1 and −1 give *ϕ*_max_ and *ϕ*_min_, respectively. For K = 2, bd *A* is a convex polygon. FujiSampler analytically determines all angles at which the maximizing character at any position changes as 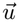 rotates through 2π radians; the trait vectors of the resulting sequences are the vertices of bd *A*. In the GB1 example, the accessible region has 326 vertices (Fig. 2C,D). For K *≥* 3, FujiSampler samples points on the boundary by drawing unit vectors 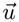 uniformly at random from the unit sphere in K dimensions and computing the corresponding trait vectors 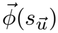. This process is stochastic and not guaranteed to identify all vertices of bd *A*.

### Genotypic density within the accessible region

Genotypic density, denoted 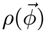, refers to the number of sequences per unit volume of trait space. Strictly speaking, both 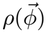 and the marginal trait distribution 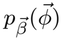 are sums of Dirac delta functions (SI Sec. S7). In what follows, we approximate these quantities by smooth functions. Kinney [44] has described a saddle-point method for estimating genotypic density when traits are additive:

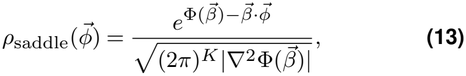

where 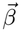 is an implicit function of 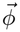 defined by the alignment condition 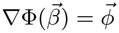. See SI Sec. S7 for a concise derivation of this equation. Note that, because of this alignment requirement, Eq. 13 has a well-defined value if and only if 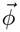 lies within the interior of *A*. The densities in Figs. 2B,D and 5B were computed by evaluating 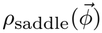 on grids within this interior.

### Target selection in region-constrained sampling

Consider a compact region ℛ of trait space containing the trait vector of at least one sequence in the interior of *A*. This region need not lie entirely within *A*. The maximum-entropy distribution subject to 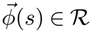 assigns equal probability 1/N_ℛ_ to each of the N_ℛ_ sequences satisfying this constraint. To sample this distribution, we first choose a target 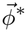 and compute the corresponding aligned tilt 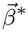. We then draw sequences from the proposal distribution 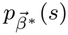, discard sequences with 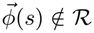, and retain each remaining sequence with probability 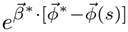. By Eq. 5, the product of the proposal probability and the acceptance probability is 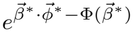, which is independent of s. For the acceptance probability to be at most one throughout ℛ, we require that

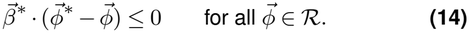

In SI Sec. S8 we show that this condition is satisfied by choosing

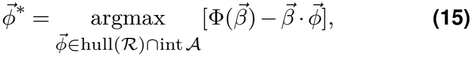

where hull(ℛ) is the convex hull of ℛ, int *A* is the interior of *A*, and 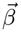 is implicitly aligned to 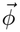. We note that the quantity maximized in Eq. 15 is the entropy of the aligned distribution, 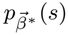 (s) (SI Eq. S25). Note also that the target 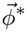 may lie on the boundary of hull(ℛ) and, if ℛ is nonconvex, may lie outside ℛ itself.

### Weight computation in region-spanning sampling

To generate sequences having a uniform trait density within a region ℛ ⊆ *A*, we sample from a mixture of tilted distributions, then discard those sequences that have traits outside of ℛ. To define this mixture of tilted distributions, we first lay down a finite set of target points 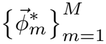 throughout ℛ, and compute the corresponding tilts 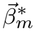. See SI Secs. S9–S10 for a discussion of different methods for placing these targets. Each sequence s is then drawn by selecting a target 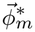 with probability *q*_*m*_, sampling s from 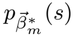, then keeping s if 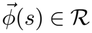. The target probabilities *q*_*m*_ are computed by deconvolution: because each marginal 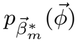 has a different covariance matrix, setting all *q*_*m*_ = 1/M will generally not produce a uniform distribution of trait values within ℛ. Instead, we choose the weights *q*_*m*_ so that the mixture density is approximately constant across the target points:

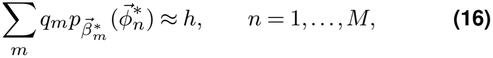

where h is a constant shared by all target points. To compute the weights *q*_*m*_, we approximate each 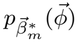 using a Gaussian distribution. Evaluating this approximation at each target 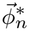 gives

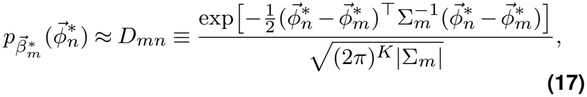

where 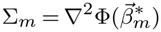. We then solve ∑ _*m*_ *w*_*m*_*D*_*mn*_ = 1 (in the least-squares sense) for nonnegative weights 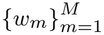, and set *q*_*m*_ = *w*_*m*_ /∑ _*n*_ *w*_*n*_.

### DeepSTARR analysis

We used the DeepSTARR model of de Almeida et al. [58] as retrained by Seitz et al. [79]. In addition to the wild-type (WT) sequence shown in Fig. 5A, we randomly selected 1,000 nonoverlapping WT sequences from the DeepSTARR test set, excluding duplicate sequences and reverse complements. We then ran *in silico* saturation mutagenesis (ISM) for each WT.

Using the resulting ISM data, we constructed a local additive model of Dev activity about each WT sequence. The baseline parameter *θ*_0_ was set to the corresponding DeepSTARR prediction for the WT and the coefficients *θ*_*lc*_ were set to the predicted effects of single-base substitutions (mutant − WT). Similarly, we built the additive model for Hamming distance by setting *θ*_0_ = 0 and *θ*_*lc*_ = 1 − *x*_*lc*_(*s*_WT_), where *s*_WT_ denotes the WT sequence.

To evaluate the additive approximation, we generated libraries of random mutants for each WT at 19 Hamming distances (d = 1 to 10, 12, 15, 20, 25, 35, 50, 75, 100, and 150). We used all 747 single mutants at d = 1 and 2,000 unique random mutants at each larger distance. Random mutants were generated by choosing d distinct positions at random and substituting each nucleotide with one of the three alternatives with equal probability. Pearson correlations were computed between additive and DeepSTARR predictions of Dev activity for each library (SI Fig. S4A).

To quantify the gain in DeepSTARR activity coverage, we generated region-spanning libraries using target vectors with constant expected Hamming distance *d* and varying additive Dev activity. Targets were placed using the adaptive grid approach described in SI Sec. S9. For comparison, we generated random mutant libraries at the same Hamming distances (Fig. 5C,D). For each library, we retained 10,000 draws with exactly *d* substitutions, including repeats. The activity span was computed as the difference between the 99th and 1st percentiles of DeepSTARR-predicted Dev activity. Differences in activity span and in the individual percentiles were computed between FujiSampler and random libraries for each WT and Hamming distance (SI Fig. S4B–D).

## Acknowledgments

We thank our colleagues David McCandlish and Peter Koo for helpful discussions. Financial support was provided by NIH grants R01HG011787 and S10OD028632.

## Data availability

The FujiSampler Python package is available for installation on PyPI (https://pypi.org/project/fujisampler/). Documentation and worked examples are provided at https://fujisampler.readthedocs.io. The package source code is available at https://github.com/jbkinney/fujisampler. All analysis code and scripts used to generate the figures in this paper are publicly available at https://github.com/jbkinney/26_sampling.

## Notes

https://fujisampler.readthedocs.io

### Competing Interest Statement

The authors have declared no competing interest.

