## Supplemental Information for "Maximum-entropy libraries of biological sequences under additive constraints"


Zhihan Liu  Justin B. Kinney


#### Contents



| | | |
|---|---|---|
| **S1** | **Preliminaries** | **1** |
| **S2** | **Tilted distributions factorize under additivity** | **2** |
| **S3** | **Gradient and Hessian of** $\Phi$ | **2** |
| **S4** | **Affine independence of** $\vec{\phi}$ **implies strict convexity of** $\Phi$ | **3** |
| **S5** | **Alignable targets and the accessible region** | **3** |
| **S6** | **Entropy of tilted distributions** | **4** |
| **S7** | **Saddle-point approximation of genotypic density** | **5** |
| **S8** | **Target selection for region-constrained sampling** | **5** |
| **S9** | **Target placement for region-spanning sampling when** $K = 1$ | **6** |
| **S10** | **Target placement for region-spanning sampling when** $K \geq 2$ | **7** |
| **S11** | **Maximum entropy given a marginal trait distribution** | **9** |
| **S12** | **Benchmarking details** | **9** |

**Figures** S1 (p. 7) S2 (p. 8) S3 (p. 12) S4 (p. 13)

**Tables** S1 (p. 10) S2 (p. 11)



#### S1 Preliminaries

Let $\mathcal{S}$ denote the set of all $C^L$ sequences of length $L$ constructed from an alphabet of $C$ characters. Each sequence $s \in \mathcal{S}$ is assigned a $K$-dimensional trait vector $\vec{\phi}(s)$. The accessible region $\mathcal{A}$ is the convex hull of these trait vectors and is therefore compact. Following [1], we denote the interior and boundary of $\mathcal{A}$ by $\operatorname{int} \mathcal{A}$ and $\operatorname{bd} \mathcal{A}$, respectively.

### S2 Tilted distributions factorize under additivity

Under additivity, the trait vector (Eq. 7 of the main text) has the form

$$\vec{\phi}(s) = \vec{\theta}_0 + \sum_l \vec{\theta}_{ls_l}, \tag{S1}$$

where $s_l$ denotes the character at position $l$ in sequence $s$. Substituting into the definition of tilted distributions (Eq. 5) gives

$$p_{\vec{\beta}}(s) = e^{\vec{\beta}\cdot\vec{\theta}_0 + \sum_l \vec{\beta}\cdot\vec{\theta}_{ls_l} - \Phi(\vec{\beta})} = e^{\vec{\beta}\cdot\vec{\theta}_0} \left( \prod_l e^{\vec{\beta}\cdot\vec{\theta}_{ls_l}} \right) e^{-\Phi(\vec{\beta})}. \tag{S2}$$

Meanwhile, exponentiating the expression for $\Phi$ in Eq. 9 gives

$$e^{\Phi(\vec{\beta})} = e^{\vec{\beta}\cdot\vec{\theta}_0} \prod_l \sum_c e^{\vec{\beta}\cdot\vec{\theta}_{lc}}. \tag{S3}$$

Substituting Eq. S3 into Eq. S2 then cancels the factor of $e^{\vec{\beta}\cdot\vec{\theta}_0}$ and yields

$$p_{\vec{\beta}}(s) = \prod_l \frac{e^{\vec{\beta}\cdot\vec{\theta}_{ls_l}}}{\sum_c e^{\vec{\beta}\cdot\vec{\theta}_{lc}}} = \prod_l p_{\vec{\beta}}(s_l|l), \tag{S4}$$

where $p_{\vec{\beta}}(c|l) \equiv e^{\vec{\beta}\cdot\vec{\theta}_{lc}} / \sum_{c'} e^{\vec{\beta}\cdot\vec{\theta}_{lc'}}$. This recovers Eq. 8 of the main text.

### S3 Gradient and Hessian of $\Phi$

Differentiating $\Phi(\vec{\beta})$ with respect to $\beta_k$ gives

$$\begin{align}
\frac{\partial \Phi}{\partial \beta_k} &= \theta_{0k} + \sum_{l=1}^{L} \frac{\sum_c \theta_{lck}\, e^{\vec{\beta}\cdot\vec{\theta}_{lc}}}{\sum_{c'} e^{\vec{\beta}\cdot\vec{\theta}_{lc'}}} \tag{S5} \\
&= \theta_{0k} + \sum_{l=1}^{L} \sum_c \theta_{lck}\, p_{\vec{\beta}}(c|l) \tag{S6} \\
&= \theta_{0k} + \sum_{l=1}^{L} \mathbb{E}_{c|l,\vec{\beta}}[\theta_{lck}] \tag{S7} \\
&= \mathbb{E}_{s|\vec{\beta}}[\phi_k(s)]. \tag{S8}
\end{align}$$

Stacking the components for $k = 1, \ldots, K$ into a $K$-dimensional vector yields

$$\nabla\Phi(\vec{\beta}) = \mathbb{E}_{s|\vec{\beta}}[\vec{\phi}(s)]. \tag{S9}$$

The gradient $\nabla\Phi(\vec{\beta})$ is therefore the mean of $\vec{\phi}$ under $p_{\vec{\beta}}$. Similarly,

$$\begin{align}
\frac{\partial^2 \Phi}{\partial \beta_k \partial \beta_{k'}} &= \sum_l \left[ \sum_c \theta_{lck}\theta_{lck'}\, p_{\vec{\beta}}(c|l) - \Big( \sum_c \theta_{lck}\, p_{\vec{\beta}}(c|l) \Big) \Big( \sum_c \theta_{lck'}\, p_{\vec{\beta}}(c|l) \Big) \right] \tag{S10} \\
&= \sum_l \mathrm{Cov}_{c|l,\vec{\beta}}[\theta_{lck}, \theta_{lck'}] \tag{S11} \\
&= \mathrm{Cov}_{s|\vec{\beta}}[\phi_k(s), \phi_{k'}(s)], \tag{S12}
\end{align}$$

and so the Hessian $\nabla^2\Phi(\vec{\beta})$ is the covariance matrix of $\vec{\phi}$ under $p_{\vec{\beta}}$.

### S4 Affine independence of $\vec{\phi}$ implies strict convexity of $\Phi$

Because $\nabla^2 \Phi(\vec{\beta})$ is a covariance matrix, it is positive semidefinite, which guarantees that $\Phi(\vec{\beta})$ is convex. To show that $\Phi(\vec{\beta})$ is actually strictly convex, suppose $\nabla^2 \Phi(\vec{\beta})$ is singular for some $\vec{\beta}$. Then there is a nonzero vector $\vec{v}$ such that

$$
\begin{align}
0 &= \vec{v}^\top \nabla^2 \Phi(\vec{\beta}) \vec{v} \tag{S13} \\
&= \vec{v}^\top \mathrm{Cov}_{s|\vec{\beta}}[\vec{\phi}(s), \vec{\phi}(s)] \vec{v} \tag{S14} \\
&= \mathrm{Cov}_{s|\vec{\beta}}[\vec{v} \cdot \vec{\phi}(s), \vec{v} \cdot \vec{\phi}(s)] \tag{S15} \\
&= \mathrm{Var}_{s|\vec{\beta}}[\vec{v} \cdot \vec{\phi}(s)]. \tag{S16}
\end{align}
$$

Because $p_{\vec{\beta}}(s) > 0$ for every sequence $s$, this implies that $\vec{v} \cdot \vec{\phi}(s)$ is constant for all $s$. This contradicts the assumption that the components of $\vec{\phi}$ are affinely independent. Therefore, no such $\vec{v}$ can exist, $\nabla^2 \Phi(\vec{\beta})$ is positive definite everywhere, and $\Phi(\vec{\beta})$ is strictly convex.

### S5 Alignable targets and the accessible region

Throughout this section we assume that the components of $\vec{\phi}$ are affinely independent. Here we show that a solution $\vec{\beta}^* \in \mathbb{R}^K$ to the equation $\nabla \Phi(\vec{\beta}^*) = \vec{\phi}^*$ exists if and only if $\vec{\phi}^* \in \mathrm{int}\, \mathcal{A}$, and that when $\vec{\beta}^*$ exists it is unique.

First we prove that $\nabla \Phi(\vec{\beta}^*) = \vec{\phi}^*$ implies $\vec{\phi}^* \in \mathrm{int}\, \mathcal{A}$. Assume that $\nabla \Phi(\vec{\beta}^*) = \vec{\phi}^*$ for some $\vec{\beta}^* \in \mathbb{R}^K$. The trait vector $\vec{\phi}^*$ is the mean of $p_{\vec{\beta}^*}(\vec{\phi})$. Consequently, $\vec{\phi}^* \in \mathcal{A}$. Now suppose $\vec{\phi}^* \in \mathrm{bd}\, \mathcal{A}$, i.e., $\vec{\phi}^*$ lives on the boundary of $\mathcal{A}$ rather than in its interior. Then $\vec{\phi}^*$ must lie on one of the supporting hyperplanes of $\mathcal{A}$, which means there must be a unit vector $\vec{u}$ such that $\vec{\phi}^*$ lies at least as far along this vector as all other $\vec{\phi}(s)$:

$$
\vec{u} \cdot [\vec{\phi}^* - \vec{\phi}(s)] \geq 0 \ \text{ for all } \ s \in \mathcal{S}. \tag{S17}
$$

However, the expectation value of the left-hand side under $p_{\vec{\beta}^*}(s)$ is zero. Since $p_{\vec{\beta}^*}(s) > 0$ everywhere as well, we must have $\vec{u} \cdot \vec{\phi}(s) = \vec{u} \cdot \vec{\phi}^*$ for all sequences $s$, which contradicts the assumption of affine independence among the $\vec{\phi}_k$. We conclude that $\vec{\phi}^*$ cannot lie on the boundary of $\mathcal{A}$, but must rather lie in its interior.

Next we prove that $\vec{\phi}^* \in \mathrm{int}\, \mathcal{A}$ implies the existence of a unique $\vec{\beta}^* \in \mathbb{R}^K$ that solves $\nabla \Phi(\vec{\beta}^*) = \vec{\phi}^*$. Assume that $\vec{\phi}^* \in \mathrm{int}\, \mathcal{A}$. This implies that $\vec{\phi}^* + \varepsilon \vec{u} \in \mathcal{A}$ for all unit vectors $\vec{u}$, where $\varepsilon = \mathrm{dist}(\vec{\phi}^*, \mathrm{bd}\, \mathcal{A})$ is the distance from $\vec{\phi}^*$ to the boundary of $\mathcal{A}$. Given any $\vec{\beta} \in \mathbb{R}^K$, choose $\vec{u}$ such that $\vec{\beta} = |\vec{\beta}| \vec{u}$. This allows us to derive a lower bound on $\Phi$:

$$
\begin{align}
\Phi(\vec{\beta}) &= \log \sum_s e^{\vec{\beta} \cdot \vec{\phi}(s)} \tag{S18} \\
&\geq \max_{s \in \mathcal{S}} \vec{\beta} \cdot \vec{\phi}(s) \tag{S19} \\
&= \max_{\vec{\phi} \in \mathcal{A}} \vec{\beta} \cdot \vec{\phi} \tag{S20} \\
&\geq \vec{\beta} \cdot (\vec{\phi}^* + \varepsilon \vec{u}) \tag{S21} \\
&= \vec{\beta} \cdot \vec{\phi}^* + \varepsilon |\vec{\beta}|. \tag{S22}
\end{align}
$$

The first inequality follows from the fact that $\log \sum_i e^{x_i} \geq \max_i x_i$ for any nonempty set of real numbers $\{x_i\}$. The subsequent equality follows from the fact that $\mathcal{A} = \text{hull}(\left\{\vec{\phi}(s) : s \in \mathcal{S}\right\})$, and so the maximum of $\vec{\beta} \cdot \vec{\phi}$ over all $\vec{\phi} \in \mathcal{A}$ is always realized at one of the generating points $\vec{\phi}(s)$. The next inequality follows from $\vec{\phi}^* + \varepsilon \vec{u}$ being within $\mathcal{A}$, and the subsequent equality from $\vec{u} \cdot \vec{u} = 1$.

Now let $f(\vec{\beta}) = \Phi(\vec{\beta}) - \vec{\beta} \cdot \vec{\phi}^*$. As argued in the main text, $\vec{\beta}^*$ satisfying $\nabla\Phi(\vec{\beta}^*) = \vec{\phi}^*$ is equivalent to $\vec{\beta}^*$ being the global minimizer of $f(\vec{\beta})$. The above argument now provides an explicit lower bound on $f(\vec{\beta})$:

$$f(\vec{\beta}) \geq |\vec{\beta}| \, \text{dist}(\vec{\phi}^*, \text{bd}\,\mathcal{A}) \quad \text{for all} \quad \vec{\beta} \in \mathbb{R}^K. \tag{S23}$$

This objective function $f(\vec{\beta})$ is therefore coercive ($f(\vec{\beta}) \to \infty$ as $|\vec{\beta}| \to \infty$). Because $f$ is also continuous, it must have a global minimum at some finite $\vec{\beta}^*$. Because $f(\vec{\beta})$ is strictly convex, this minimum must be unique. Every target trait vector $\vec{\phi}^* \in \text{int}\,\mathcal{A}$ therefore has a unique aligned tilt $\vec{\beta}^* \in \mathbb{R}^K$.

This proof establishes that $\nabla\Phi(\vec{\beta})$ is a bijection from $\mathbb{R}^K$ onto $\text{int}\,\mathcal{A}$. In particular, this mapping has an inverse $(\nabla\Phi)^{-1}(\vec{\phi}^*)$ that maps every target $\vec{\phi}^*$ in the interior of $\mathcal{A}$ to a unique tilt vector $\vec{\beta}^* \in \mathbb{R}^K$.

To minimize $f$, we use damped Newton's method with an Armijo backtracking line search (Algorithms 9.5 and 9.2, respectively, of Boyd and Vandenberghe [2]). Because $f$ is coercive, its sublevel sets are compact. Moreover, because $f$ is smooth and has a positive-definite Hessian, it is strongly convex and its Hessian is Lipschitz continuous on each of these sets. These properties guarantee global convergence of the algorithm (Sec. 9.5.3 of Boyd and Vandenberghe [2]).

#### S6 Entropy of tilted distributions

The Shannon entropy of an exponentially tilted distribution can be computed directly from its log partition function. Using Eq. 5 of the main text, we find that

$$\begin{aligned} H(p_{\vec{\beta}}) &= -\sum_s p_{\vec{\beta}}(s) \log p_{\vec{\beta}}(s) \\ &= -\sum_s p_{\vec{\beta}}(s) \left[\vec{\beta} \cdot \vec{\phi}(s) - \Phi(\vec{\beta})\right] \\ &= \Phi(\vec{\beta}) - \vec{\beta} \cdot \nabla\Phi(\vec{\beta}). \end{aligned} \tag{S24}$$

In particular, when the tilt $\vec{\beta}^*$ is aligned to a target trait vector $\vec{\phi}^*$, we have

$$H(p_{\vec{\beta}^*}) = \Phi(\vec{\beta}^*) - \vec{\beta}^* \cdot \vec{\phi}^*. \tag{S25}$$

Thus, the minimum value of the objective function in Eq. 11 of the main text is the entropy of the resulting tilted distribution.

We now show that this entropy is the maximum possible for any sequence distribution having mean trait vector $\vec{\phi}^*$. Consider an arbitrary distribution $q(s)$ satisfying this same constraint on the mean. The Kullback–Leibler divergence between $q(s)$ and $p_{\vec{\beta}^*}(s)$ is

$$\begin{aligned} D_{\text{KL}}(q \| p_{\vec{\beta}^*}) &= \sum_s q(s) \log \frac{q(s)}{p_{\vec{\beta}^*}(s)} \\ &= -H(q) - \sum_s q(s) \left[\vec{\beta}^* \cdot \vec{\phi}(s) - \Phi(\vec{\beta}^*)\right] \\ &= \Phi(\vec{\beta}^*) - \vec{\beta}^* \cdot \vec{\phi}^* - H(q) \\ &= H(p_{\vec{\beta}^*}) - H(q). \end{aligned} \tag{S26}$$

Because the Kullback–Leibler divergence is nonnegative and vanishes if and only if the two distributions are identical, $p_{\vec{\beta}^*}(s)$ is the unique maximum-entropy distribution having mean trait vector $\vec{\phi}^*$.

#### S7 Saddle-point approximation of genotypic density

Here we provide a self-contained derivation of the saddle-point approximation of Kinney [3]. The genotypic density at a target trait vector $\vec{\phi}^*$ is defined in terms of the Dirac delta function as

$$\rho(\vec{\phi}^*) \equiv \sum_s \delta\big(\vec{\phi}(s) - \vec{\phi}^*\big). \tag{S27}$$

The marginal trait density of a tilted distribution is therefore

$$p_{\vec{\beta}}(\vec{\phi}^*) = \sum_s p_{\vec{\beta}}(s)\delta\big(\vec{\phi}(s) - \vec{\phi}^*\big) \tag{S28}$$

$$= \sum_s e^{\vec{\beta}\cdot\vec{\phi}(s) - \Phi(\vec{\beta})}\delta\big(\vec{\phi}(s) - \vec{\phi}^*\big) \tag{S29}$$

$$= e^{\vec{\beta}\cdot\vec{\phi}^* - \Phi(\vec{\beta})} \sum_s \delta\big(\vec{\phi}(s) - \vec{\phi}^*\big) \tag{S30}$$

$$= e^{\vec{\beta}\cdot\vec{\phi}^* - \Phi(\vec{\beta})}\, \rho(\vec{\phi}^*), \tag{S31}$$

and so

$$\rho(\vec{\phi}^*) = e^{\Phi(\vec{\beta}) - \vec{\beta}\cdot\vec{\phi}^*}\, p_{\vec{\beta}}(\vec{\phi}^*). \tag{S32}$$

For additive traits, we approximate $p_{\vec{\beta}}(\vec{\phi})$ by a Gaussian with mean $\nabla\Phi(\vec{\beta})$ and covariance matrix $\nabla^2\Phi(\vec{\beta})$. Substituting into the expression above gives

$$\rho(\vec{\phi}^*) \approx e^{\Phi(\vec{\beta}) - \vec{\beta}\cdot\vec{\phi}^*} \frac{\exp\left\{-\frac{1}{2}[\vec{\phi}^* - \nabla\Phi(\vec{\beta})]^\top [\nabla^2\Phi(\vec{\beta})]^{-1} [\vec{\phi}^* - \nabla\Phi(\vec{\beta})]\right\}}{\sqrt{(2\pi)^K\, |\nabla^2\Phi(\vec{\beta})|}}. \tag{S33}$$

We expect this approximation to be best when $\vec{\phi}^*$ equals the mean of $p_{\vec{\beta}}(\vec{\phi})$, i.e., when $\vec{\beta} = \vec{\beta}^*$ is aligned with $\vec{\phi}^*$. This yields the saddle-point approximation

$$\rho_{\text{saddle}}(\vec{\phi}^*) = \frac{e^{\Phi(\vec{\beta}^*) - \vec{\beta}^*\cdot\vec{\phi}^*}}{\sqrt{(2\pi)^K\, |\nabla^2\Phi(\vec{\beta}^*)|}}. \tag{S34}$$

#### S8 Target selection for region-constrained sampling

Let $F(\vec{\phi}) = \Phi(\vec{\beta}) - \vec{\beta}\cdot\vec{\phi}$, where $\vec{\beta}$ is implicitly aligned to $\vec{\phi}$ so that $\nabla\Phi(\vec{\beta}) = \vec{\phi}$. Differentiating gives

$$\begin{aligned}
\nabla_{\vec{\phi}} F(\vec{\phi}) &= \sum_k \frac{\partial \Phi}{\partial \beta_k} \nabla_{\vec{\phi}} \beta_k - \vec{\beta} - \sum_k \phi_k \nabla_{\vec{\phi}} \beta_k \\
&= \sum_k \left( \frac{\partial \Phi}{\partial \beta_k} - \phi_k \right) \nabla_{\vec{\phi}} \beta_k - \vec{\beta} \\
&= -\vec{\beta},
\end{aligned}$$

where the last equality follows from the alignment condition.

Let $\vec{\phi}^*$ be an interior point of $\mathcal{A}$ that maximizes $F$ over the convex hull of $\mathcal{R}$. For any $\vec{\phi} \in \mathcal{R}$, the line segment $\vec{\phi}_t = (1-t)\vec{\phi}^* + t\vec{\phi}$ (where $0 \leq t \leq 1$) lies in this hull. Since $F(\vec{\phi}_t)$ attains its maximum at $t = 0$, its right derivative at $t = 0$ must be nonpositive, i.e.,

$$0 \geq \left. \frac{d}{dt} F(\vec{\phi}_t) \right|_{t=0^+} = \nabla_{\vec{\phi}} F(\vec{\phi}^*) \cdot (\vec{\phi} - \vec{\phi}^*) = \vec{\beta}^* \cdot (\vec{\phi}^* - \vec{\phi}). \tag{S35}$$

It follows that the quantity $e^{\vec{\beta}^* \cdot (\vec{\phi}^* - \vec{\phi})}$ is at most one throughout $\mathcal{R}$ and can therefore be used as an acceptance probability. Multiplying by the proposal probability gives

$$p_{\vec{\beta}^*}(s)\, e^{\vec{\beta}^* \cdot [\vec{\phi}^* - \vec{\phi}(s)]} = e^{\vec{\beta}^* \cdot \vec{\phi}^* - \Phi(\vec{\beta}^*)},$$

which is independent of $s$. Thus, all sequences drawn from $p_{\vec{\beta}^*}(s)$ that satisfy $\vec{\phi}(s) \in \mathcal{R}$ and are accepted with probability $e^{\vec{\beta}^* \cdot [\vec{\phi}^* - \vec{\phi}(s)]}$ are effectively sampled with equal probability.

In practice, numerical errors in solving Eq. 15 of the main text can lead to small violations of Eq. 14. To account for these errors, we compute

$$\delta = \max_{\vec{\phi} \in \mathcal{R}} \vec{\beta}^* \cdot (\vec{\phi}^* - \vec{\phi}).$$

Since the inner product is an affine function of $\vec{\phi}$, it suffices to evaluate it only at the vertices of $\text{hull}(\mathcal{R})$ and take the maximum. We then use the acceptance probability

$$e^{\vec{\beta}^* \cdot [\vec{\phi}^* - \vec{\phi}(s)] - \delta}.$$

This correction ensures that acceptance probabilities never exceed one and preserves uniform sampling over sequences in $\mathcal{R}$. When Eq. 15 is solved exactly, $\delta = 0$.

#### S9 Target placement for region-spanning sampling when $K = 1$

Given an interval $[\phi_{\text{lo}}, \phi_{\text{hi}}] \subseteq [\phi_{\text{min}}, \phi_{\text{max}}]$, FujiSampler places a set of target points $\{\phi_m^*\}$ throughout the interval using one of two methods. Both methods start at the midpoint $\phi_0^* = \frac{1}{2}(\phi_{\text{lo}} + \phi_{\text{hi}})$ and proceed independently in each direction, stopping before the next target would reach or cross either endpoint.

**Uniform grid.** Targets are evenly spaced according to

$$\phi_{m+1}^* = \phi_m^* + \Delta, \qquad \phi_{m-1}^* = \phi_m^* - \Delta, \tag{S36}$$

where $\Delta$ is a user-supplied absolute spacing.

**Adaptive grid.** Targets are instead spaced in proportion to the local standard deviation of the tilted distribution, $\sigma(\phi) \equiv \sqrt{\Phi''(\beta)}$, where $\beta$ is aligned to $\phi$:

$$\phi_{m+1}^* = \phi_m^* + z\,\sigma(\phi_m^*), \qquad \phi_{m-1}^* = \phi_m^* - z\,\sigma(\phi_m^*), \tag{S37}$$

where $z$ is a user-specified relative spacing that sets the number of local standard deviations between consecutive targets.

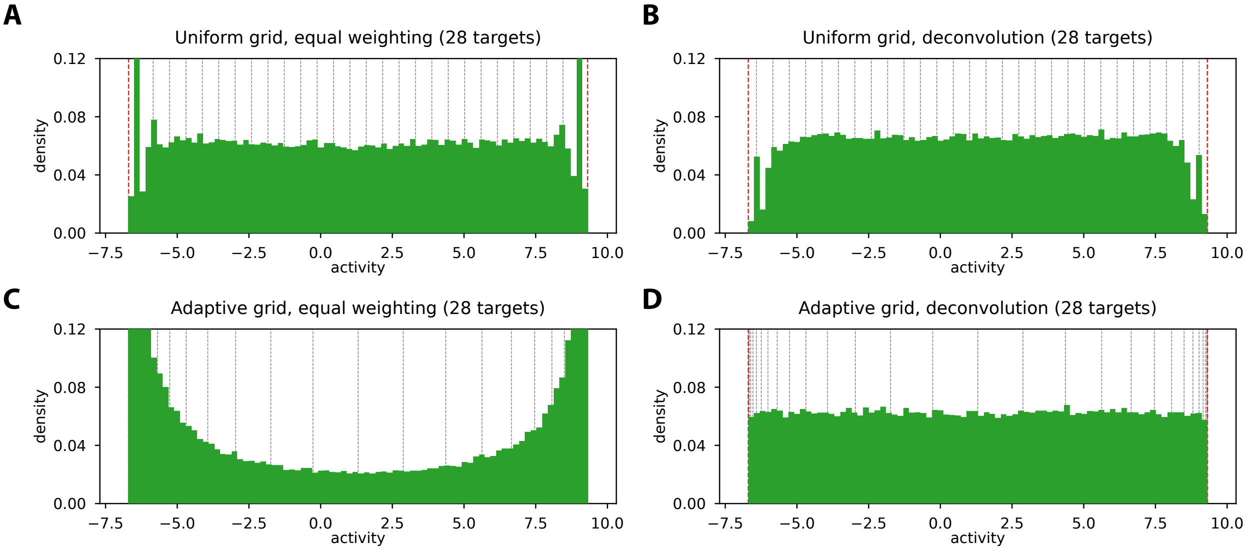


Figure S1: **Strategies for region-spanning sampling in one trait dimension.** Activity distributions of $10^5$ sequences sampled from the *lac* promoter model using four candidate sampling strategies. Gray dashed lines indicate the targets $\phi_m^*$, and red dashed lines indicate the limits of the accessible region. The adaptive grid (C,D) yields $M = 28$ targets at $z = 1.5$. For comparison, we placed 28 uniformly spaced targets throughout the region (A,B). Panels (A) and (C) use uniform target probabilities ($q_m = 1/M$), while panels (B) and (D) use deconvolved target probabilities ($q_m = w_m / \sum_n w_n$, with weights computed as described in Methods).

Fig. S1 illustrates the results of region-spanning sampling using the two grid methods with and without the deconvolution procedure described in Methods. Comparing panel (A) with panel (B), we see that uniform grid target placement results in edge effects, either with or without deconvolution. This is due to the width of each tilted distribution becoming small relative to grid spacing near $\phi_{\min}$ and $\phi_{\max}$. Comparing panel (C) with panel (D), we see that deconvolution of target probabilities is essential for producing a uniform distribution of sampled traits when the grid is uneven. Both an adaptive grid and deconvolution are therefore recommended when carrying out region-spanning sampling near the boundary of the accessible region in $K = 1$ dimension.

#### S10 Target placement for region-spanning sampling when $K \geq 2$

For $K \geq 2$, FujiSampler places target points $\{\vec{\phi}_m^*\}$ throughout $\mathcal{R}$ using one of three methods (Fig. S2). Although these target placement algorithms accommodate arbitrary $K \geq 2$, FujiSampler currently supports these methods only for $K = 2$.

**Tensor-product grid.** Each axis uses the one-dimensional uniform-grid rule (SI Sec. S9), and targets are placed at every point of the Cartesian product of these per-axis grids, subject to membership in $\mathcal{R}$.

**Bridson placement.** Targets are placed using Bridson's Poisson-disk algorithm [4]. Starting from a user-supplied seed point, candidates are proposed at random within an annulus of radius $[\Delta, 2\Delta]$ around each “active” (as opposed to “inactive”) placed point and accepted if they lie at

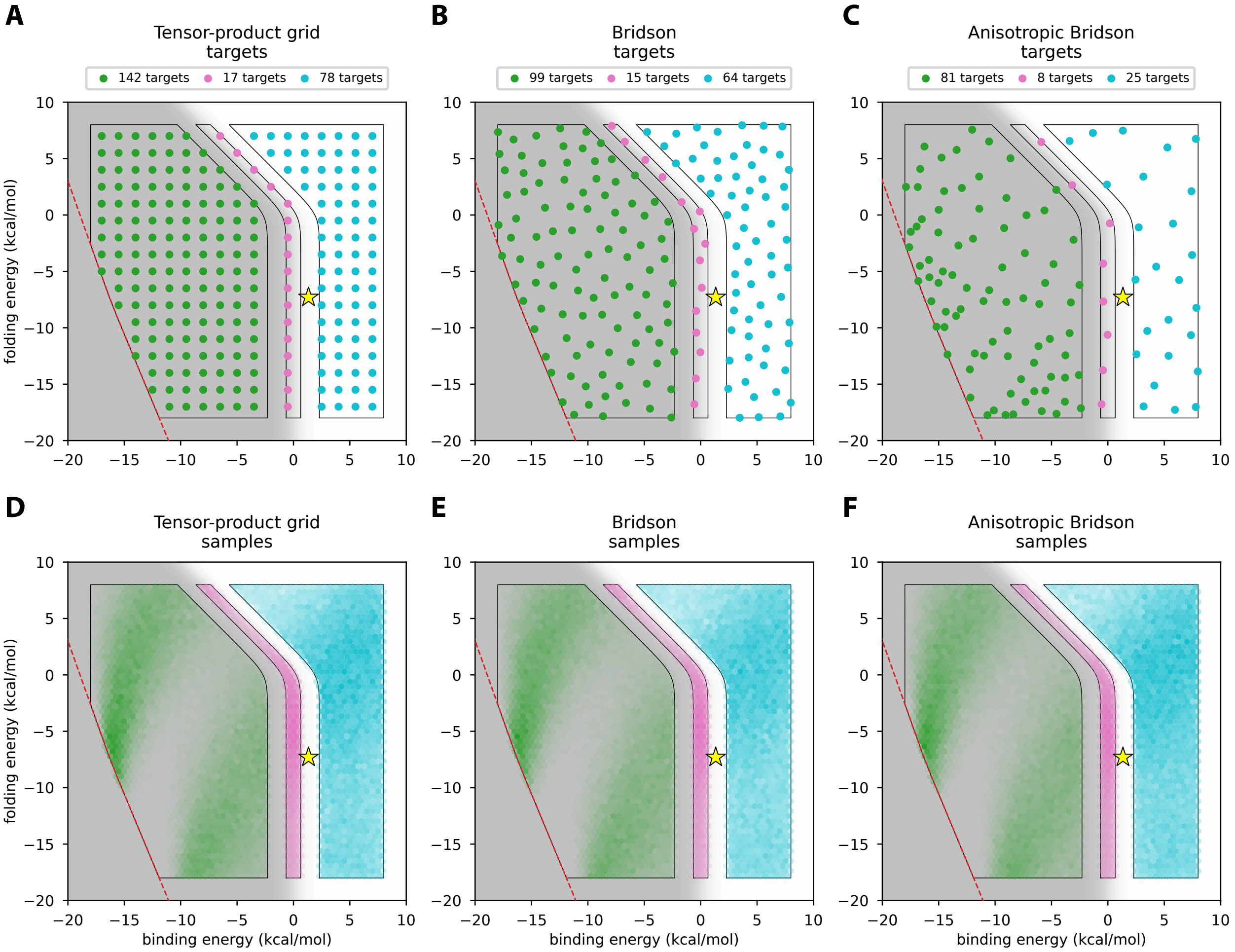


Figure S2: **Strategies for region-spanning sampling in two or more trait dimensions.** Shown are three target-placement methods compatible with $K \geq 2$, applied to the GB1 two-trait landscape ($\Delta G_{\text{bind}}$, $\Delta G_{\text{fold}}$): a tensor-product grid (A,D), Bridson placement (B,E), and anisotropic Bridson placement (C,F). Panels (A)–(C) show the targets $\vec{\phi}_m^*$ placed separately within each of the three regions $\mathcal{R}$ defined in Fig. 3D. Panels (D)–(F) show region-spanning libraries of $10^5$ sequences per region, with target probabilities computed by deconvolution (Methods). The tensor-product grid and Bridson placement both use an absolute spacing of $\Delta = 1.5$ kcal/mol, while anisotropic Bridson placement uses a relative spacing of $r = 0.5$ with resolution $\eta = 1$ kcal/mol.

a Euclidean distance of at least $\Delta$ from every other placed point. A point is deemed inactive if a specified number of successive proposals based on that point fail. The algorithm terminates when no active points are left or a specified time limit is reached. For the GB1 examples, we used 100 proposals and a time limit of 10 s per region.

**Anisotropic Bridson placement.** Targets are placed about a point $\vec{\phi}^*$ by the same active-list algorithm, but the isotropic exclusion ball of radius $\Delta$ is replaced by a per-target Mahalanobis ellipsoid scaled by the local saddle-point covariance $\Sigma_m = \nabla^2 \Phi(\vec{\beta}_m^*) + \eta^2 I$, where $\eta > 0$ (which we call the “resolution”) serves to regularize this covariance matrix near $\text{bd}\,\mathcal{A}$ [5, 6]. Candidates are proposed uniformly within the ellipsoidal shell corresponding to Mahalanobis distances between $r$ and $2r$ from $\vec{\phi}^*$, where $r > 0$ (the “relative spacing” parameter) is provided by the user. Fig. S2 compares the three grid point methods on the GB1 landscape. In this specific case, all three methods actually produce very similar trait distributions; this is likely because the spread of each tilted distribution is large compared to the spacing between the targets.

#### S11 Maximum entropy given a marginal trait distribution

If the probability $p(s)$ assigned to a sequence $s$ depends on $s$ only through its trait vector $\vec{\phi}(s)$, and $p(\vec{\phi})$ is its marginal distribution, then $p(s)$ is the unique maximum-entropy distribution on sequence space consistent with this marginal distribution. To see this, note that $\vec{\phi}$ is a deterministic function of $s$, and that the chain rule for entropy thus gives

$$H(s) = H(\vec{\phi}) + H(s \mid \vec{\phi}). \tag{S38}$$

Specifying $p(\vec{\phi})$ fixes the first term on the right, while the second term is maximized by assigning equal probability to all sequences having the same trait vector. Consequently, $p(s) = w(\vec{\phi}(s))$ for some function $w$. The same argument applies approximately at finite resolution, provided that sequence probabilities vary little within each trait bin.

All three sampling methods have this property. For mean-constrained sampling, Eq. 5 of the main text gives

$$w(\vec{\phi}) = e^{\vec{\beta}^* \cdot \vec{\phi} - \Phi(\vec{\beta}^*)}. \tag{S39}$$

For region-constrained sampling, all $N_{\mathcal{R}}$ sequences with trait vectors in $\mathcal{R}$ are equally probable, so

$$w(\vec{\phi}) = \begin{cases} 1/N_{\mathcal{R}}, & \vec{\phi} \in \mathcal{R}, \\ 0, & \text{otherwise,} \end{cases} \tag{S40}$$

For region-spanning sampling, mixing the tilted distributions and discarding sequences outside $\mathcal{R}$ gives

$$w(\vec{\phi}) = \begin{cases} \dfrac{1}{P_{\text{accept}}} \displaystyle\sum_m q_m e^{\vec{\beta}_m^* \cdot \vec{\phi} - \Phi(\vec{\beta}_m^*)}, & \vec{\phi} \in \mathcal{R}, \\ 0, & \text{otherwise.} \end{cases} \tag{S41}$$

where $P_{\text{accept}}$ is the probability that a sequence drawn from the mixture has a trait vector in $\mathcal{R}$. The maximum-entropy result thus holds for any choice of target probabilities $q_m$, regardless of how closely the resulting trait distribution approximates uniformity.

#### S12 Benchmarking details

Fig. 4 of the main text compares FujiSampler with two greedy algorithms on 16 sampling tasks drawn from Fig. 3. For each sampling task, we first used FujiSampler to generate a reference pool of $5,000$ sequences. We then computed the standard deviation $\sigma_k$ of each trait component for the sequences in that pool. Each greedy algorithm was then run as follows. To generate a new sequence, the algorithm first chose a target trait $\vec{\phi}^*$ from among the trait values of sequences in the pool. Then, starting from a random initial sequence $s$, the algorithm iteratively mutated $s$ in order to minimize $\|\vec{\phi}(s) - \vec{\phi}^*\|^2$. The search stopped once $\vec{\phi}(s)$ entered the acceptance box defined by $\phi_k^* \pm 0.1\sigma_k$ for all traits $k$, once no improving single-point mutations to $s$ could be found, or once the maximum number of steps was reached. Sequences that reached their acceptance box were kept; all others were discarded. For tasks with a specified region $\mathcal{R}$, the retained sequences also had to lie within $\mathcal{R}$. The two greedy algorithms differ in how the iterative improvements are carried out.

- *Greedy (best position)*: At each step, the single best-improving (position, character) pair is chosen. To reduce runtime, we limited this algorithm to at most $L$ steps per sequence.

- *Greedy (random position)*: At each step, one position is chosen randomly from the set of positions that admit an objective-improving mutation, and the best mutation at that position is chosen. To reduce runtime, we limited this algorithm to at most $2L$ steps per sequence.

For each task, we requested $N = 1{,}000$ accepted sequences from FujiSampler and allowed each greedy algorithm up to $N$ attempts. Each method was allocated a wall-clock budget of 2 s per task. We performed five independent rounds of benchmarking on an Apple M4 Pro, using the same reference pool across rounds. Two metrics were recorded: wall-clock time per accepted sequence, and the mean pairwise Hamming distance among accepted sequences, estimated from up to $2 \times 10^4$ randomly chosen pairs. Tables S1 and S2 report both metrics for all three methods, with times log-transformed before averaging.

| Sampling strategy | Task | Method | $n$ | $\log_{10}$(time/seq, ms) | Hamming dist. |
| --- | --- | --- | --- | --- | --- |
| Mean-constrained sampling | i | Greedy (random pos) | 1000 ± 0 | -1.08 ± 0.02 | 55.93 ± 0.02 |
| | | Greedy (best) | 1000 ± 0 | -1.62 ± 0.00 | 56.21 ± 0.02 |
| | | FujiSampler | 1000 ± 0 | **-2.62 ± 0.02** | **56.24 ± 0.03** |
| | ii | Greedy (random pos) | 1000 ± 0 | -0.66 ± 0.01 | 46.02 ± 0.25 |
| | | Greedy (best) | 1000 ± 0 | -1.18 ± 0.01 | 50.98 ± 0.06 |
| | | FujiSampler | 1000 ± 0 | **-2.61 ± 0.02** | **51.97 ± 0.05** |
| | iii | Greedy (random pos) | 986 ± 3 | -0.36 ± 0.00 | 16.14 ± 0.09 |
| | | Greedy (best) | 1000 ± 0 | -0.70 ± 0.01 | 32.64 ± 0.04 |
| | | FujiSampler | 1000 ± 0 | **-2.62 ± 0.01** | **33.76 ± 0.11** |
| Region-constrained sampling | i | Greedy (random pos) | 995 ± 2 | -1.10 ± 0.01 | 55.97 ± 0.02 |
| | | Greedy (best) | 998 ± 1 | -1.63 ± 0.02 | 56.22 ± 0.04 |
| | | FujiSampler | 1000 ± 0 | **-2.43 ± 0.02** | **56.26 ± 0.01** |
| | ii | Greedy (random pos) | 980 ± 2 | -0.70 ± 0.01 | 49.32 ± 0.11 |
| | | Greedy (best) | 993 ± 2 | -1.27 ± 0.00 | 52.41 ± 0.04 |
| | | FujiSampler | 1000 ± 0 | **-2.08 ± 0.01** | **53.42 ± 0.03** |
| | iii | Greedy (random pos) | 951 ± 8 | -0.34 ± 0.01 | 20.66 ± 0.09 |
| | | Greedy (best) | 989 ± 2 | -0.75 ± 0.00 | 35.58 ± 0.05 |
| | | FujiSampler | 1000 ± 0 | **-1.87 ± 0.01** | **37.24 ± 0.03** |
| Region-spanning sampling | i | Greedy (random pos) | 999 ± 0 | -0.64 ± 0.01 | 52.36 ± 0.21 |
| | | Greedy (best) | 1000 ± 0 | -1.07 ± 0.01 | **55.21 ± 0.11** |
| | | FujiSampler | 1000 ± 0 | **-2.51 ± 0.01** | 55.14 ± 0.04 |

Table S1: **Benchmarking results for the *lac* promoter example**. Roman numerals indicate sampling tasks drawn from Fig. 3 panels A, C, and E. $n$ is the number of accepted sequences out of $N = 1{,}000$ requested. Values are means and standard deviations over five replicates. Boldface indicates, for each task, the lowest mean log time per sequence or the highest mean pairwise Hamming distance.

| Sampling strategy | Task | Method | $n$ | $\log_{10}$(time/seq, ms) | Hamming dist. |
| --- | --- | --- | ---: | ---: | ---: |
| Mean-constrained sampling | i | Greedy (random pos) | 1000 ± 0 | -0.79 ± 0.00 | 51.48 ± 0.02 |
| | | Greedy (best) | 1000 ± 0 | -1.38 ± 0.01 | 51.96 ± 0.01 |
| | | FujiSampler | 1000 ± 0 | **-2.52 ± 0.02** | **52.16 ± 0.01** |
| | ii | Greedy (random pos) | 1000 ± 0 | -0.36 ± 0.00 | 40.82 ± 0.17 |
| | | Greedy (best) | 1000 ± 0 | -0.90 ± 0.01 | 46.53 ± 0.05 |
| | | FujiSampler | 1000 ± 0 | **-2.53 ± 0.01** | **48.68 ± 0.02** |
| | iii | Greedy (random pos) | 836 ± 2 | -0.02 ± 0.01 | 23.24 ± 0.13 |
| | | Greedy (best) | 909 ± 6 | -0.39 ± 0.01 | 28.75 ± 0.10 |
| | | FujiSampler | 1000 ± 0 | **-2.53 ± 0.02** | **34.60 ± 0.04** |
| Region-constrained sampling | i | Greedy (random pos) | 805 ± 13 | -0.06 ± 0.01 | 29.49 ± 0.07 |
| | | Greedy (best) | 971 ± 3 | **-0.61 ± 0.00** | 37.08 ± 0.07 |
| | | FujiSampler | 1000 ± 0 | -0.54 ± 0.01 | **41.14 ± 0.03** |
| | ii | Greedy (random pos) | 678 ± 14 | 0.08 ± 0.01 | 25.27 ± 0.07 |
| | | Greedy (best) | 967 ± 4 | -0.50 ± 0.00 | 31.50 ± 0.03 |
| | | FujiSampler | 1000 ± 0 | **-0.79 ± 0.02** | **36.36 ± 0.03** |
| | iii | Greedy (random pos) | 614 ± 15 | 0.14 ± 0.01 | 24.02 ± 0.15 |
| | | Greedy (best) | 959 ± 5 | -0.46 ± 0.00 | 29.42 ± 0.06 |
| | | FujiSampler | 1000 ± 0 | **-0.58 ± 0.01** | **34.47 ± 0.03** |
| Region-spanning sampling | i | Greedy (random pos) | 919 ± 7 | -0.10 ± 0.00 | 25.52 ± 0.05 |
| | | Greedy (best) | 985 ± 4 | -0.54 ± 0.01 | 34.00 ± 0.07 |
| | | FujiSampler | 1000 ± 0 | **-2.02 ± 0.01** | **38.30 ± 0.07** |
| | ii | Greedy (random pos) | 788 ± 11 | 0.00 ± 0.01 | 22.93 ± 0.13 |
| | | Greedy (best) | 951 ± 5 | -0.45 ± 0.01 | 29.92 ± 0.09 |
| | | FujiSampler | 1000 ± 0 | **-1.69 ± 0.00** | **34.65 ± 0.04** |
| | iii | Greedy (random pos) | 672 ± 8 | 0.12 ± 0.00 | 18.97 ± 0.17 |
| | | Greedy (best) | 696 ± 6 | -0.17 ± 0.01 | 23.91 ± 0.09 |
| | | FujiSampler | 1000 ± 0 | **-2.12 ± 0.01** | **26.66 ± 0.27** |

Table S2: **Benchmarking results for the GB1 example**. Roman numerals indicate the sampling tasks drawn from Fig. 3 panels B, D, and F.

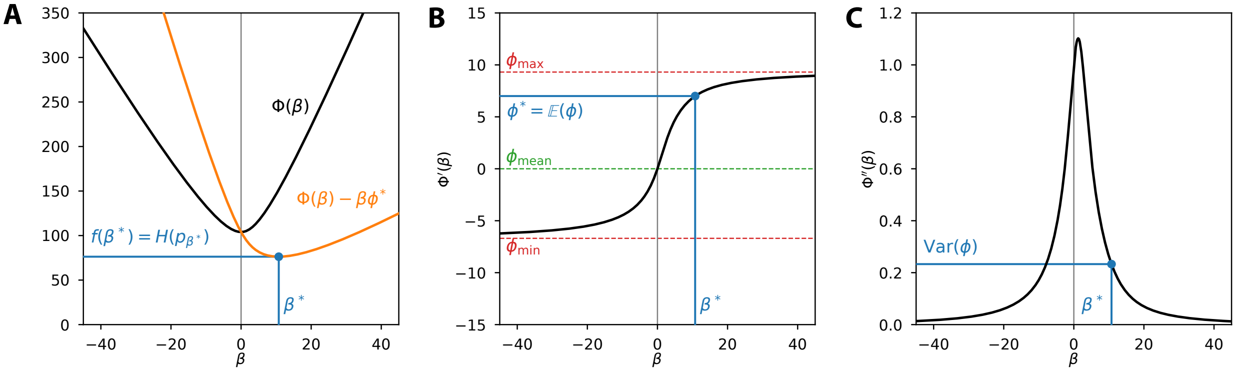


Figure S3: **Tilt alignment for the *lac* promoter model.** Shown are the log partition function $\Phi(\beta)$ and its first two derivatives for the additive landscape of Fig. 1B. **(A)** The log partition function $\Phi(\beta)$ (black) and the objective $f(\beta) = \Phi(\beta) - \beta\phi^*$ (orange) for a target mean activity of $\phi^* = 7$. The blue marker indicates the aligned tilt $\beta^*$, which minimizes $f$ (Eq. 11). Note that the minimum value of the objective function, $f(\beta^*)$, is also the Shannon entropy of the aligned distribution, $H(p_{\beta^*})$ (see Sec. S6). **(B)** $\Phi'(\beta)$, the mean activity under the tilted distribution $p_\beta$. This function increases monotonically from $\phi_{\mathrm{min}}$ to $\phi_{\mathrm{max}}$ (red dashed lines), passing through the random-library mean $\phi_{\mathrm{mean}}$ (green dashed line) at $\beta = 0$. Consequently, every target $\phi^*$ in the interior of the accessible interval corresponds to a unique tilt $\beta^*$ satisfying $\Phi'(\beta^*) = \phi^*$ (Eq. 10). Blue lines indicate this correspondence for the target mean in panel A. **(C)** $\Phi''(\beta)$, the variance of activity under $p_\beta$. Blue lines indicate the aligned tilt $\beta^*$ and the corresponding variance $\mathrm{Var}(\phi) = \Phi''(\beta^*)$. The variance is strictly positive for all finite $\beta$ but approaches zero as $|\beta| \to \infty$. This explains why the activity distributions in Fig. 3A narrow as their target means approach either end of the accessible interval.

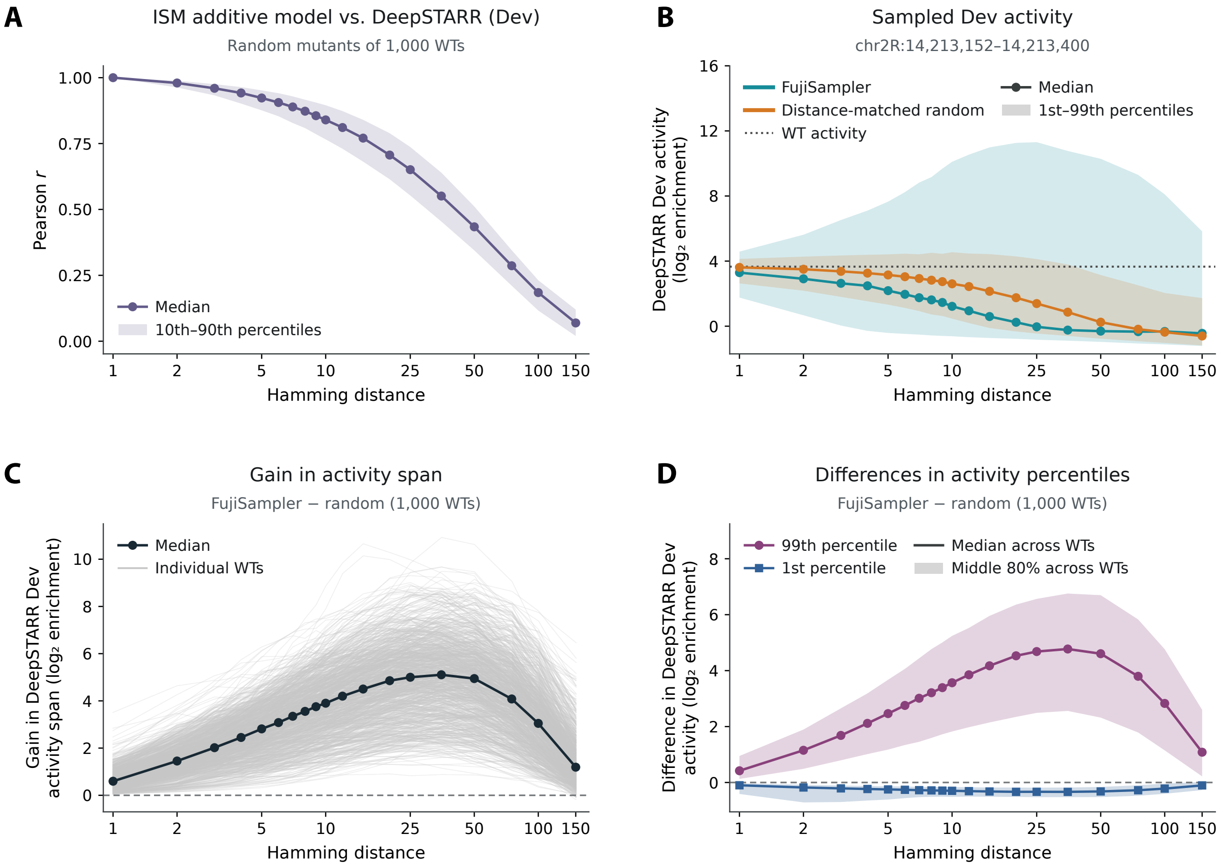


Figure S4: **Evaluation of enhancer sampling with DeepSTARR.** **(A)** Pearson correlation between DeepSTARR and local additive predictions of developmental (Dev) activity, plotted against Hamming distance from the wild-type (WT) sequence. For each of 1,000 WT sequences, a local additive approximation was obtained from DeepSTARR by *in silico* saturation mutagenesis. Correlations were computed from 2,000 random mutants at each distance greater than 1 (and all 747 single mutants at distance equal to 1). The line shows the median and shading shows the 10th–90th percentiles across WTs. **(B)** Comparison of DeepSTARR activity for FujiSampler libraries and random libraries constructed based on the WT sequence in Fig. 5. Solid lines show medians, shading shows the 1st–99th percentiles, and the dotted line marks WT activity. **(C)** Gain in span of DeepSTARR activities for FujiSampler libraries relative to random libraries. Span is defined as the 1st–99th percentile range within each library. Gray lines show results for individual WTs; the black line shows the median. **(D)** Differences in extreme percentiles for FujiSampler libraries vs. random libraries. Lines show medians; shading shows 10th–90th percentiles across WTs. In B–D, region-spanning and random libraries were generated using 10,000 sequences at each Hamming distance from the same corresponding WT.
